# Penguins, proximity, perils: recent Southern Ocean warming exposes emperor and Adélie penguin colonies to marine heatwaves and sea-ice change

**DOI:** 10.64898/2026.12.08.772336

**Authors:** Raven Quilestino-Olario, Yan Ropert-Coudert, Akiko Kato, Sonja Berg, Bernd Wagner

## Abstract

Marine heatwaves (MHWs) can alter marine habitats and prey availability, yet environmental exposure around Antarctic penguin colonies remains poorly understood. We examined MHWs and sea-ice concentration around Adélie (*Pygoscelis adeliae*) and emperor (*Aptenodytes forsteri*) penguin colonies across the Southern Ocean during 1982–2025 using two satellite-derived products, OISST (0.25^◦^) and OSTIA (0.05^◦^). We assessed long-term trends, ranked major circumpolar MHWs and evaluated colony exposure within 100 and 250 km buffers. Total annual MHW days increased across much of the Southern Ocean in both products, although median trends differed substantially (+1.32 and +5.97 days decade^−1^, respectively), while frequency and sea-ice trends showed greater disagreement. Adélie colonies generally exhibited higher composite exposure than emperor colonies at both buffer distances, with the Bellingshausen–Amundsen sector emerging as the principal hotspot. Exposure estimates were strongly correlated between products (*r* = 0.73–0.74), although greater agreement was observed for Adélie than for emperor colonies. MHW intensity peaked during fledging in Adélie penguins and during fledging or moulting in emperor penguins, depending on the dataset. Four of eleven documented adverse demographic events overlapped major circumpolar MHWs. In 1985, unusually low adult survival in emperor penguins at Pointe Géologie coincided with a 41-day major MHW in OSTIA, with local MHW activity detected approximately 3 km from the colony. During the 2016–17 Adélie penguin breeding failure at Île des Pétrels, MHW activity occurred within 250 km but not within 100 km, alongside strongly positive sea-ice anomalies. In contrast, temporal overlap with major MHWs at Halley Bay and in the Bellingshausen Sea did not correspond to local MHW activity within 250 km during the shared dates. These findings highlight the importance of geographical proximity, life-cycle timing and concurrent sea-ice conditions when assessing the potential consequences of marine extremes for Antarctic penguins.

## 1 Introduction

Marine heatwaves (MHWs) are discrete periods of anomalously warm ocean temperatures that persist for days to months and can extend from local to basin scales (Hobday et al., 2016). Their frequency and duration have increased globally over recent decades (Oliver et al., 2018), with consequences for marine habitats and food webs. For seabirds, MHWs can affect habitat use, foraging behaviour, reproductive success and survival, often indirectly through changes in prey distribution, abundance and energetic quality (Piatt et al., 2024).

Studies on little penguins (*Eudyptula minor*) illustrate the ecological importance of ocean temperature variability. Reduced thermal stratification in coastal waters off southern Australia was associated with lower foraging efficiency and breeding success (Ropert-Coudert, Kato, and Chiaradia, 2009). During a MHW off southeastern Australia, little penguins preferentially used relatively cooler waters, with habitat use associated with local thermal structure and prey abundance (Evans et al., 2020). In Western Australia, MHWs were associated with poorer breeding outcomes and dietary changes, while the population declined substantially following the extreme 2011 event (Cannell et al., 2024). More broadly, an assessment of the frequency, duration and intensity of climatic extremes across the habitats of all 18 penguin species identified emperor (*Aptenodytes forsteri*) and Adélie penguins (*Pygoscelis adeliae*) among the species facing the greatest cumulative environmental extremes (Gimeno et al., 2025).

Despite growing evidence of the ecological consequences of MHWs for penguins, geographical differences in MHW frequency, duration and intensity around individual Antarctic penguin colonies remain poorly understood, particularly in relation to changes in sea ice. Both Adélie and emperor penguins depend on marine and sea-ice conditions throughout critical stages of their annual cycles (Garcia Borboroglu and Boersma, 2013; Ainley et al., 2026), yet their colonies are distributed across Antarctic regions with contrasting sea-ice trends (Parkinson, 2019).

Here, we assess MHWs and sea-ice concentration (SIC) around Adélie and emperor penguin colonies across the Southern Ocean from 1982 to 2025 using NOAA Optimum Interpolation Sea Surface Temperature version 2.1 (OISST; 0.25° resolution) and Met Office Operational Sea Surface Temperature and Ice Analysis (OSTIA; 0.05° resolution). Building on recent research on marine heatwaves in polar regions (Gurumoorthi and Luis, 2025; Gurumoorthi and Luis, 2026; Athanase et al., 2026; Schmaltz et al., 2026), we compare estimates of environmental change derived from these two datasets. We characterise colony-level environmental exposure using trends in MHW frequency, total annual MHW days, mean intensity and the magnitude of SIC change within 100 and 250 km of breeding colonies. We compare exposure between species and regions, examine MHW and SIC conditions during key life-cycle stages, and assess the temporal overlap and spatial proximity of major MHWs to documented adverse demographic events involving breeding success and adult survival. Our aim is to identify where and when Antarctic penguin colonies are most exposed to marine thermal extremes and changing sea-ice conditions.

## 2 Materials & methods

### 2.1 Environmental datasets

Daily sea surface temperature (SST) and SIC data were obtained from two global datasets from OISST and OSTIA. OISST combines satellite and in situ observations, using sea-ice information to estimate SST in ice-affected regions (Reynolds et al., 2007; Banzon et al., 2020). OSTIA similarly combines satellite and in situ observations to provide daily SST estimates, together with sea-ice area fraction (SIF), which was treated as SIC throughout this study. OISST enables comparison with previous circumpolar MHW assessments (Gurumoorthi and Luis, 2025; Gurumoorthi and Luis, 2026), whereas the finer spatial resolution of OSTIA allows a more detailed representation of coastal waters around penguin colonies. Comparing both products also allows us to assess the consistency of MHW and SIC estimates across datasets. Both datasets were analysed across the Southern Ocean south of 50°S for 1982–2025.

### 2.2 Marine heatwave detection and trends

MHWs were identified separately in OISST and OSTIA using the *heatwaveR* package (Schlegel and Smit, 2018). Following Hobday et al. (2016), MHWs were defined as periods of at least five consecutive days when SST exceeded a seasonally varying threshold, calculated for each ocean grid cell using the 1982–2011 reference period. We adopted the more restrictive 95th percentile rather than the conventional 90th percentile, following Huang et al. (2021) for Arctic MHWs. Events separated by gaps of no more than two days were merged (Hobday et al., 2016; Schlegel and Smit, 2018). For each grid cell, we calculated annual MHW frequency, total MHW days and mean intensity, together with monthly MHW days and mean intensity. Annual trends over 1982–2025 were estimated using ordinary least-squares linear regression (Oliver et al., 2018) and expressed per decade.

### 2.3 Identification and ranking of major Southern Ocean marine heatwave events

To identify MHWs affecting the Southern Ocean as a whole, we first calculated the daily average SST across the study region, accounting for differences in grid-cell area with latitude (Li, Wu, and Song, 2026). We then applied the same 95th-percentile MHW detection criteria and 1982–2011 reference period to this regional temperature record to identify candidate large-scale events. For each event, we examined its duration, the largest proportion of the Southern Ocean experiencing MHW conditions on any given day, and its cumulative intensity burden.

The cumulative intensity burden describes the combined influence of how warm an event was, how much of the ocean it affected and how long it lasted. Following the principle of integrating MHW intensity across space and time (Darmaraki et al., 2019; Scannell et al., 2024), it was calculated as:

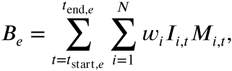

where *B_e_* is the cumulative intensity burden of event *e*, *w_i_* = cos(*φ_i_*) accounts for differences in grid-cell area with latitude, *I_i,t_* is the local MHW intensity on day *t*, and *M_i,t_* indicates whether an MHW was active at that location and time (1 = active; 0 = inactive). In practical terms, the calculation adds the intensity of all active MHW grid cells for each day and then sums these values across the event’s duration. Events with greater intensity, wider spatial coverage or longer duration therefore generally receive higher scores.

The ten events with the highest cumulative intensity burdens in each dataset were classified as major Southern Ocean MHWs for further analysis, as these events were generally longer and more spatially extensive than lower-ranked events (see Section 3.6). For each major event, maps were produced showing the mean local MHW intensity during days with active MHW conditions.

### 2.4 Sea-ice concentration anomalies and trends

SIC anomalies were calculated independently from OISST and OSTIA to examine changes in sea-ice conditions across the Southern Ocean. For each ocean grid cell, annual mean SIC was calculated from daily observations and compared with the corresponding 1982–2011 mean. Monthly anomalies were similarly calculated by subtracting the 1982–2011 average for each calendar month, accounting for seasonal differences in sea-ice coverage. Positive anomalies indicate greater sea-ice coverage than the reference period, whereas negative anomalies indicate reduced coverage. Linear trends in annual SIC anomalies were estimated for 1982–2025 using ordinary least-squares regression, with slopes expressed per decade.

### 2.5 Comparison between OISST and OSTIA

To assess the consistency of environmental conditions represented by OISST and OSTIA, both datasets were aggregated to a common 0.25° grid. Major Southern Ocean MHWs were paired according to overlapping event dates, and their spatial intensity patterns were compared using Pearson correlation coefficients, mean differences (OSTIA minus OISST) and mean absolute errors. Comparisons were conducted using both the full duration of each event and the dates shared by each matched pair, allowing differences in event timing to be distinguished from differences in spatial intensity. Sea-ice concentration anomalies were also compared between datasets on the same grid. Anomalies were calculated relative to the 1982–2011 climatology, with agreement assessed using spatial correlations, mean differences and mean absolute errors. Monthly SIC anomalies were additionally compared across corresponding months and years to examine the consistency of seasonal and interannual sea-ice variability.

### 2.6 Penguin colony exposure to environmental change

Colony locations for Adélie and emperor penguins were obtained from the Mapping Application for Penguin Populations and Projected Dynamics (MAPPPD) database (Humphries et al., 2017; Che-Castaldo, Humphries, and Lynch, 2023). Where multiple records existed for a colony, the most recent record was retained. Circular buffers with radii of 100 and 250 km were applied to all colonies of both species. These distances were selected with reference to documented penguin movements and foraging ranges (Ancel et al., 1992; Hrbáček et al., 2018; see Figure 1 in Michelot et al., 2021). Given that foraging ranges vary among colonies, individuals and breeding stages, the buffers provide consistent spatial scales for comparing nearby and broader marine environments rather than delineating actual foraging habitats.

**Figure 1.**
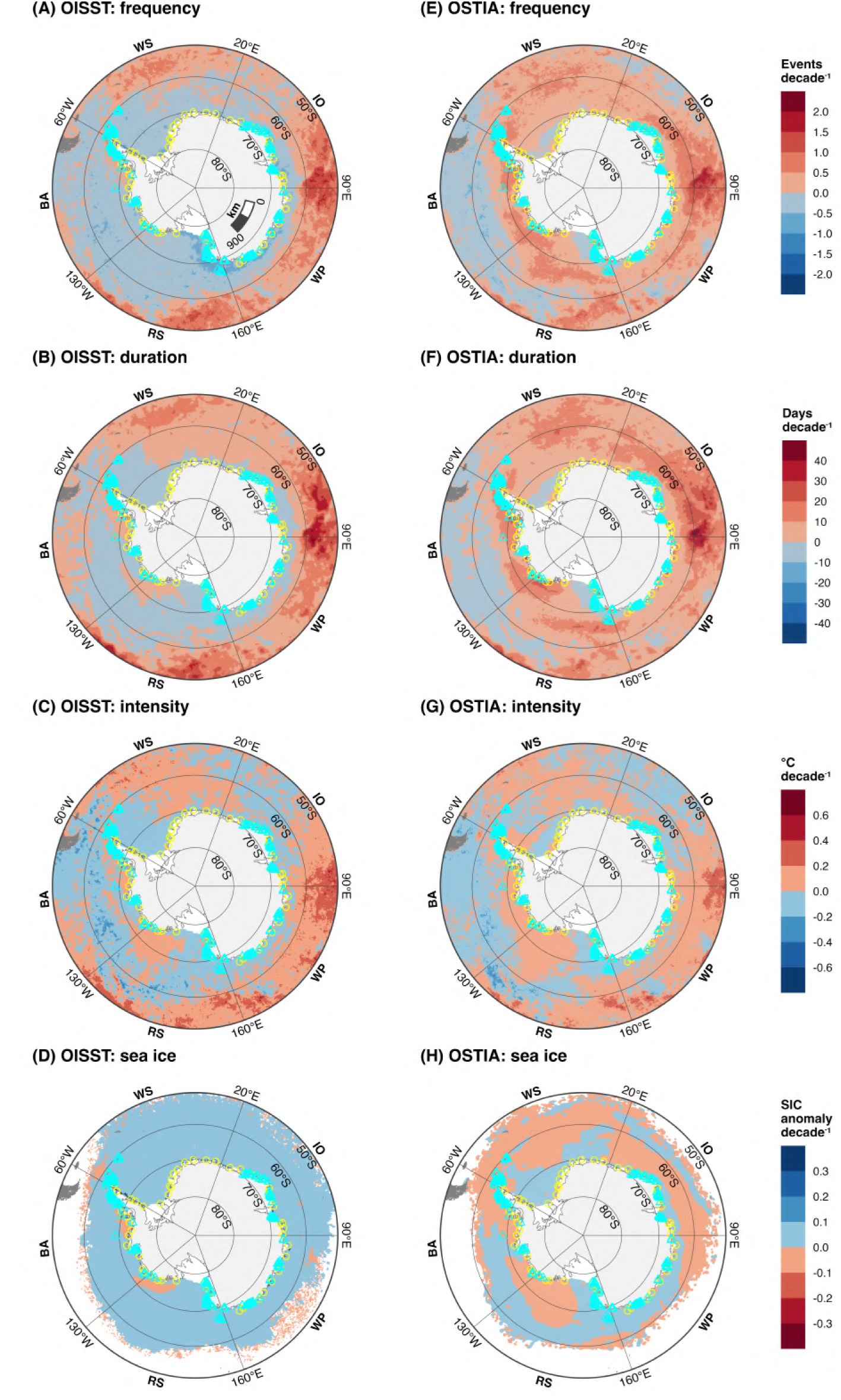
Circumpolar trends in marine heatwave and sea-ice metrics south of 50°S derived from OISST and OSTIA for 1982 to 2025. Panels show pixel-wise trends in marine heatwave frequency (A,E), total annual duration (B,F), annual mean intensity (C,G), and annual sea-ice anomaly trends (D,H) from OISST (A–D) and OSTIA (E–H). Adélie penguin colonies are shown as cyan open triangles and emperor penguin colonies as yellow open circles. Frequency, duration, and intensity panels use the same colour direction, with redder shades indicating more positive trends and bluer shades indicating more negative trends. In the sea-ice panels, the colour scale is reversed so that negative sea-ice trends align visually with positive marine heatwave trends. OISST trend fields were masked against the British Antarctic Survey land polygon (https://doi.org/10.5285/981b1444-c57e-40f1-b6e9-884b44cad00e) before plotting, whereas OSTIA fields are shown as provided by the processed product.

Within each buffer, we calculated the spatial mean of the 1982–2025 trends in MHW frequency, total annual MHW days, mean intensity and SIC anomalies. The absolute magnitude of the SIC trend was used to represent sea-ice change regardless of direction. Each metric was standardised using a *z*-score (e.g., Helldén and Tottrup, 2008), and the four standardised metrics were averaged with equal weighting, provided that at least three were available. Higher composite exposure scores indicate greater combined increases in MHW activity and/or greater SIC change relative to other colonies, rather than actual environmental exposure of individual penguins or ecological impacts. Exposure indices were calculated separately for each dataset and buffer size. Species differences were assessed using Welch’s *t*-tests and Wilcoxon rank-sum tests, while cross-dataset agreement was evaluated using Pearson and Spearman correlations, mean differences and mean absolute errors. The two buffer sizes allowed us to assess the sensitivity of exposure estimates to the spatial extent considered.

### 2.7 Regional differences in coastal environmental trends

To examine regional differences in environmental change, the Southern Ocean was divided into five sectors following Parkinson (2019): Ross Sea (RS; 160◦E–130◦W), Bellingshausen–Amundsen Sea (BA; 130◦W–60◦W), Weddell Sea (WS; 60◦W–20◦E), Indian Ocean (IO; 20◦E–90◦E) and western Pacific (WP; 90◦E–160◦E). Within 100 and 250 km of the Antarctic coastline in each sector, grid-cell trends in MHW frequency, total annual MHW days, mean intensity and SIC anomalies were summarised separately for OISST and OSTIA using the mean, median, standard deviation, interquartile range and proportions of positive and negative trends.

### 2.8 Historical adverse penguin demographic events and environmental overlap

To examine whether major Southern Ocean MHWs coincided with adverse penguin demographic outcomes, we compiled eleven literature-documented cases of unusually low breeding success, extensive or complete breeding failure, or reduced adult survival spanning 1985–2022 (Figure 7). These comprised four Adélie penguin (Irvine, Clarke, and Kerry, 2000; Barbraud, Delord, and Weimerskirch, 2015; Ropert-Coudert, Kato, Meyer, et al., 2015; Ropert-Coudert, Kato, Shiomi, et al., 2018; Wilson et al., 2016) and seven emperor penguin records (Barbraud and Weimerskirch, 2001; Barbraud, Delord, and Weimerskirch, 2015; Fretwell and Trathan, 2019; Schmidt and Ballard, 2020; Fretwell, Boutet, and Ratcliffe, 2023) across all five Southern Ocean sectors. Reported environmental pressures included reduced prey availability, elevated SST, extreme rainfall, persistent sea ice restricting access to foraging grounds, iceberg-associated fast-ice persistence and premature loss of breeding fast ice.

For each record, we identified the colony or affected region, geographical coordinates and an ecological observation window based on the reported period and available temporal precision. For the annual adult survival record in 1985, the calendar year was used as an approximate observation window. These windows were compared with the ten highest-ranked Southern Ocean MHWs identified independently in OISST and OSTIA. Temporal overlap was expressed as the number of shared days and as a proportion of both the ecological observation window and the MHW duration. Spatial proximity was initially assessed using the full-event MHW footprints and the distance to the nearest affected grid cell. Daily local MHW activity within 100 and 250 km of affected locations was then examined during the shared dates, considering the number of days with active MHW conditions, proximity and intensity. Monthly SIC anomalies for months intersecting the overlap periods were summarised within the same buffers relative to the 1982–2011 reference conditions. These analyses distinguished temporal coincidence, local MHW activity and concurrent sea-ice anomalies to provide environmental context for adverse demographic outcomes rather than establish causality. Potential delayed demographic responses to MHWs were not assessed.

## 3 Results

### 3.1 Circumpolar MHW trends showed partial agreement between OISST and OSTIA

Total annual MHW days increased across much of the Southern Ocean in both datasets, representing the most consistently increasing MHW metric (Figure 1). Median trends reached +1.32 days decade^−1^ in OISST and +5.97 days decade^−1^ in OSTIA, with increases in 58.6% and 80.4% of grid cells, respectively (Figure 1B,F). Mean intensity trends were weaker, with median values close to zero and increases in 51.5% and 57.2% of grid cells, respectively (Figure 1C,G). MHW frequency trends differed between datasets, with a negative median in OISST (−0.07 events decade^−1^) and a positive median in OSTIA (+0.25 events decade^−1^; Figure 1A,E). Spatial agreement between datasets was strongest for mean intensity (*r* = 0.69), followed by total annual MHW days (*r* = 0.60) and frequency (*r* = 0.50). SIC anomaly trends showed the weakest spatial agreement (*r* = 0.34; Figure 1D,H). Trends were predominantly positive in OISST (93.5% of grid cells; median = +0.0167 decade^−1^), whereas OSTIA trends were centred near zero, with 55.9% of grid cells showing decreases. OSTIA generally yielded lower SIC trend values than OISST, with a mean difference of −0.0234 decade^−1^ across 87,590 matched grid cells.

### 3.2 Colony-scale exposure was generally higher for Adélie than for emperor penguins

Adélie colonies consistently exhibited higher mean and median composite exposure scores than emperor colonies across both datasets and buffer sizes (Figure 2). Species differences were more pronounced in OISST, where mean exposure scores at 250 km were 0.05 for Adélie colonies and −0.26 for emperor colonies, compared with 0.02 and −0.10 in OSTIA, respectively. Welch’s *t*-tests indicated significant species differences at both buffer sizes in OISST, whereas Wilcoxon rank-sum tests showed significant differences at 250 km in both datasets. Colony-level exposure scores were strongly correlated between datasets (*r* = 0.74 and 0.73 at 100 and 250 km, respectively). Agreement was stronger for Adélie colonies (*r* = 0.78 at both distances) than for emperor colonies (*r* = 0.47–0.57), with greater discrepancies in colony rankings for the latter (Figure 2C,F). The individual index components revealed contrasting patterns between species (Supplementary Figure 1). In OISST, Adélie colonies exhibited higher standardised MHW frequency, total annual MHW days and mean intensity, whereas emperor colonies showed greater sea-ice change. In OSTIA, species differences were smaller, with slightly higher frequency and annual MHW days for Adélie colonies and higher mean intensity for emperor colonies.

**Figure 2.**
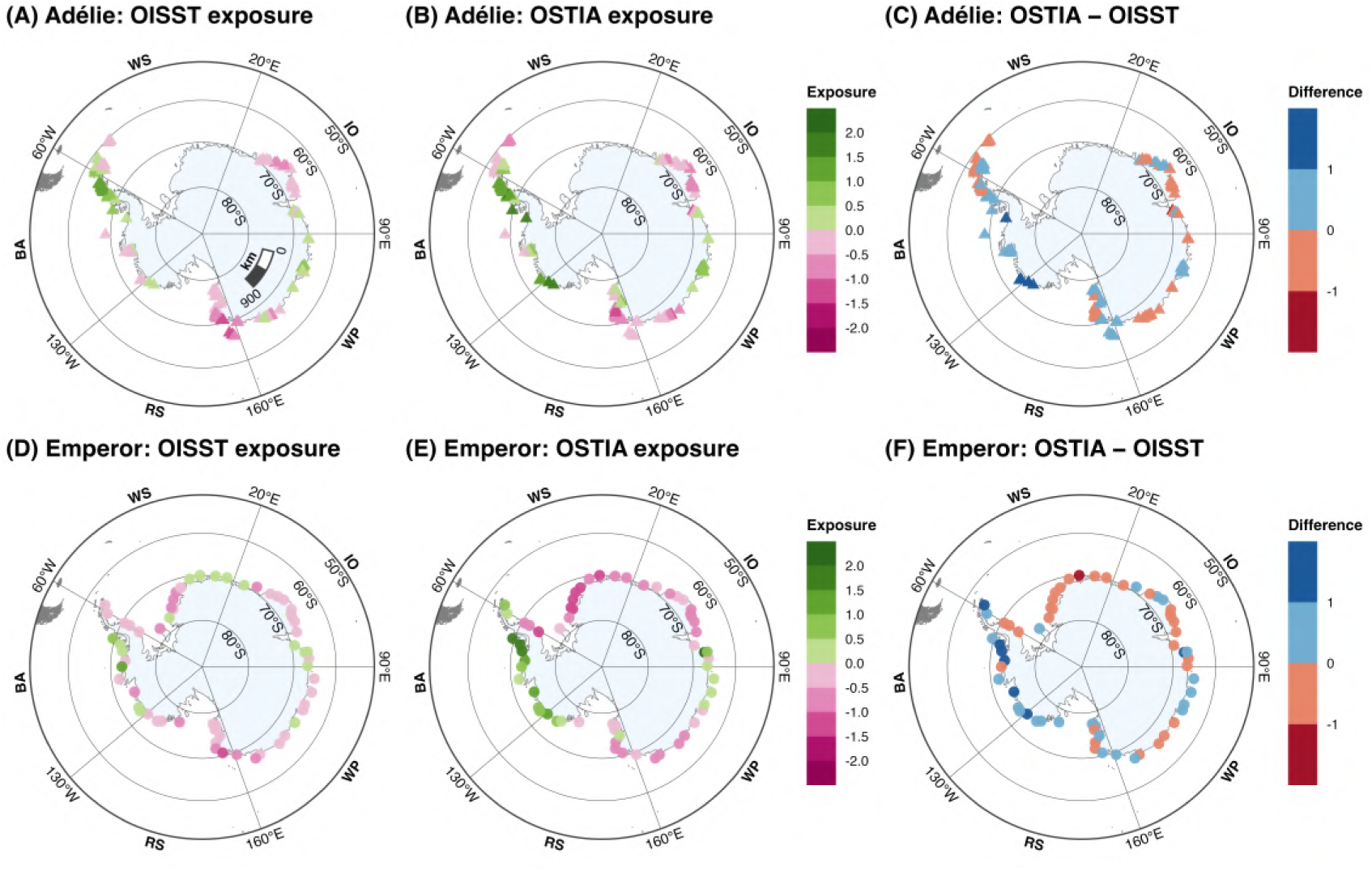
Colony-scale composite exposure index for current Adélie and emperor penguin colonies derived from OISST and OSTIA within 100 km buffers. Panels (A) and (B) show Adélie colony exposure based on OISST and OSTIA, respectively, and panel (C) shows the inter-dataset difference calculated as OSTIA minus OISST. Panels (D) and (E) show the equivalent results for emperor colonies, with panel (F) showing the corresponding difference. Exposure index scores combine standardised trends in marine heatwave frequency, total annual duration, annual mean intensity, and sea-ice change magnitude. Positive values indicate relatively higher composite exposure and negative values indicate relatively lower composite exposure within each dataset.

### 3.3 Colony hotspots differed in geographical distribution and cross-dataset agreement

The highest-ranked colony hotspots were distributed differently between species (Table 1). All five leading Adélie colonies were located along the western Antarctic Peninsula, with mean exposure scores of 1.50–1.51. Four of the five leading emperor colonies were located in the Bellingshausen Sea region, while Barrier Bay, the highest-ranked emperor colony, was located in the Indian Ocean sector. Emperor colonies showed a wider range of exposure scores (0.83–1.21) and greater cross-dataset differences than Adélie colonies (mean absolute differences of 1.22 and 0.22, respectively). This contrast extended to colonies ranked 6–30, for which Adélie colonies maintained higher mean exposure scores (1.35 compared with 0.08) and smaller cross-dataset differences (0.15 compared with 0.60; Supplementary Tables 1 and 2). Nevertheless, substantial discrepancies occurred in both species, exceeding 1.4 exposure units at several colonies, including Barrier Bay, where the difference reached 1.79 (Figure 2C,F).

**Table 1.** Top five current Adélie and top five current emperor penguin colonies ranked by mean composite exposure index across OISST and OSTIA within 100 km buffers. Mean exposure was calculated as the average of the OISST and OSTIA exposure indices for each colony. Dataset difference is calculated as OSTIA minus OISST.

| Species | Rank | Colony name | Longitude | Latitude | OISST exposure | OSTIA exposure | Mean exposure | Dataset difference |
|---|---|---|---|---|---|---|---|---|
| Adélie | 1 | Holdfast Point | −66.6 | −66.8 | 1.65 | 1.36 | 1.51 | −0.29 |
|  | 2 | Andresen Island Site 2 | −66.7 | −66.9 | 1.66 | 1.35 | 1.50 | −0.31 |
|  | 3 | Andresen Island Site 1 | −66.6 | −66.9 | 1.64 | 1.36 | 1.50 | −0.28 |
|  | 4 | Darbel Island | −65.9 | −66.4 | 1.56 | 1.44 | 1.50 | −0.12 |
|  | 5 | Cape Evensen | −65.7 | −66.2 | 1.56 | 1.44 | 1.50 | −0.12 |
| Emperor | 1 | Barrier Bay | 81.9 | −67.2 | 0.31 | 2.11 | 1.21 | 1.79 |
|  | 2 | Rothschild Island | −72.2 | −69.5 | 0.65 | 1.64 | 1.14 | 0.99 |
|  | 3 | Pfrogner Point | −89.9 | −72.6 | 1.10 | 0.72 | 0.91 | −0.38 |
|  | 4 | Verdi Inlet | −74.8 | −71.6 | 0.20 | 1.61 | 0.91 | 1.41 |
|  | 5 | Smyley | −78.8 | −72.3 | 0.07 | 1.60 | 0.83 | 1.53 |

### 3.4 Bellingshausen–Amundsen was the principal regional hotspot of colony exposure

The Bellingshausen–Amundsen sector consistently exhibited the highest mean colony exposure for both species, datasets and buffer sizes (Supplementary Figure 2). At 250 km, mean exposure scores for Adélie colonies reached 0.83 in OISST and 0.75 in OSTIA, compared with 0.13 and 0.96 for emperor colonies, respectively. Mean exposure was positive in Bellingshausen–Amundsen and negative when all other sectors were combined, regardless of species, dataset or buffer size. The environmental components underlying this regional hotspot differed between species and datasets (Figure 3). Adélie colonies consistently exhibited positive standardised MHW frequency, total annual MHW days and mean intensity, with mean *z*-scores ranging from 1.27 to 1.62 in OISST and from 0.71 to 1.18 in OSTIA. For emperor colonies, MHW components were weakly negative or near zero in OISST, whereas all four exposure components were positive in OSTIA, particularly at 250 km. Outside Bellingshausen–Amundsen, MHW components were generally weaker or negative in the Ross Sea and Indian Ocean sectors and more variable in the Weddell Sea. Sea-ice change did not consistently follow the regional MHW patterns.

**Figure 3.**
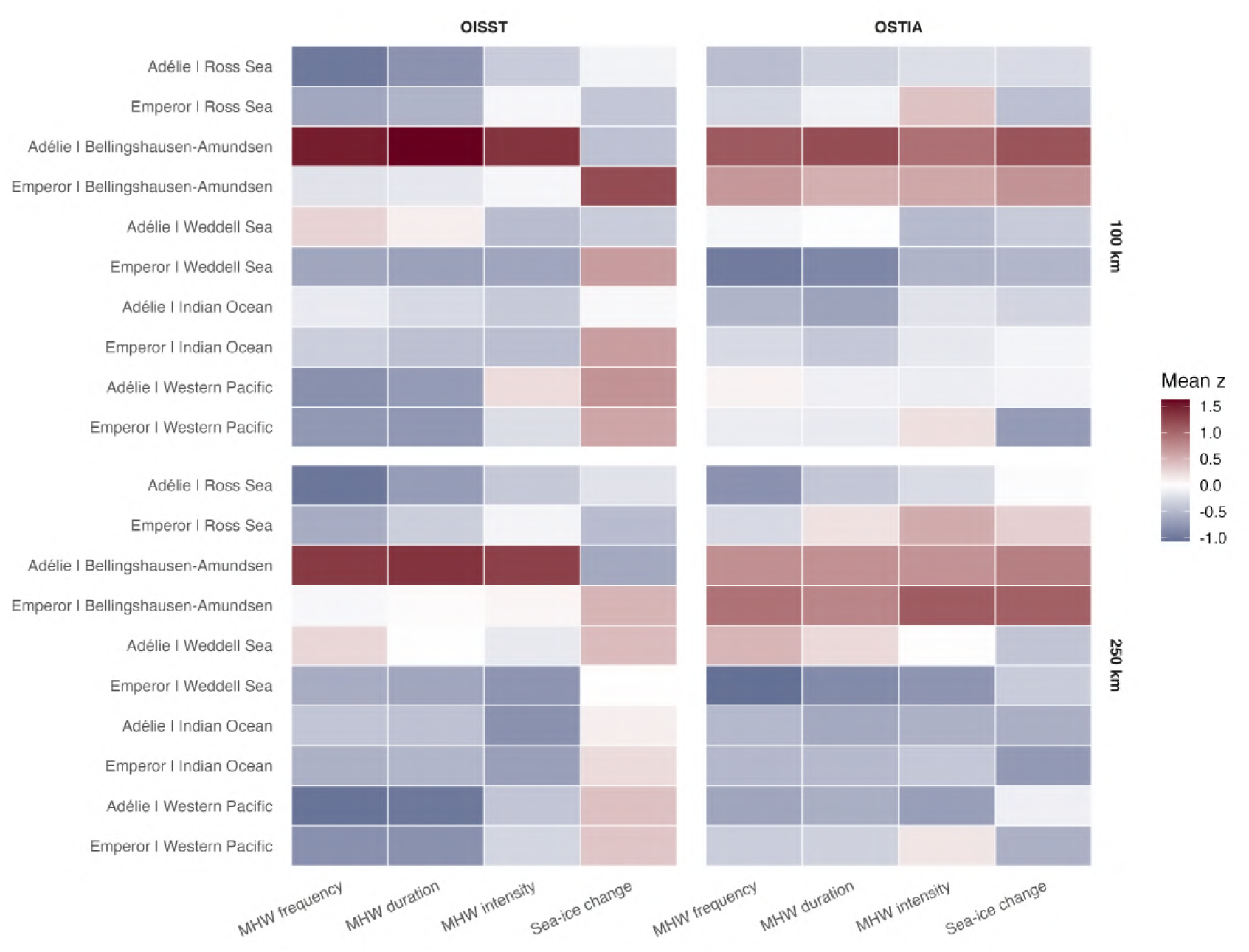
Mean standardised component values underlying the sector-based colony exposure analysis for Adélie and emperor penguins across Antarctic sectors. Panels are grouped by dataset (OISST and OSTIA) and buffer size (100 km and 250 km). Rows show species-sector combinations and columns show the four standardised components contributing to the composite exposure index: MHW frequency, MHW duration, MHW intensity, and sea-ice change. Warmer colours indicate higher mean standardised values and cooler colours indicate lower mean standardised values.

### 3.5 Life-cycle timing structured colony exposure to MHWs and sea-ice anomalies

#### 3.5.1 Adélie penguins

Adélie penguins return to their colonies in spring, breed in summer, moult in late summer to early autumn and migrate through autumn and winter (Figure 4A; Garcia Borboroglu and Boersma, 2013). Within 100 km of Adélie colonies, mean MHW days per half-month peaked during fledging in both OISST (0.53 days) and OSTIA (0.98 days), although migration showed similarly high values in OISST. Mean MHW intensity also peaked during fledging, reaching 1.20 °C and 0.86 °C, respectively. Regional patterns were more consistent for MHW intensity than for MHW days (Figure 4B–F). In both datasets, intensity peaked during fledging across all five sectors, with the highest values occurring in Bellingshausen–Amundsen (OISST: 1.60 °C; OSTIA: 1.25 °C). In contrast, the timing of maximum MHW days varied among sectors and datasets, with the highest values occurring during migration in Bellingshausen–Amundsen in OISST (0.81 days) and fledging in the Ross Sea in OSTIA (1.55 days). SIC anomalies were positive across all life-cycle stages in OISST, peaking during chick rearing at the species level (0.052). OSTIA anomalies were generally closer to zero and slightly negative during migration, settlement and egg laying. The largest positive sector-level anomalies in both datasets occurred in the western Pacific, during fledging in OISST (0.073) and chick rearing in OSTIA (0.028).

**Figure 4.**
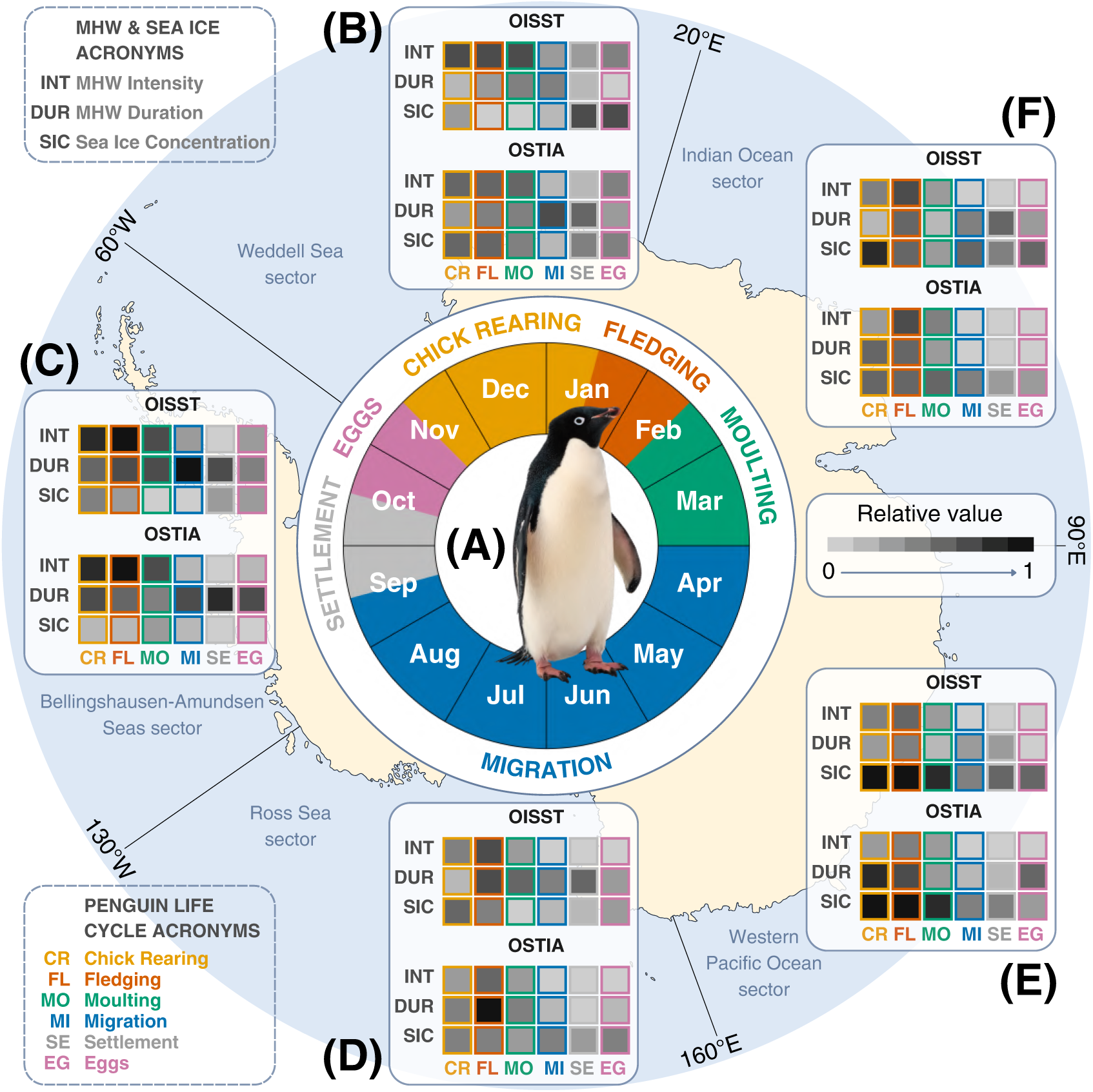
Half-month life-cycle exposure of Adélie penguin colonies to marine heatwave and sea-ice conditions across Antarctic sectors. Panel (A) shows the Adélie annual life-cycle wheel used to assign each half-month to a biological stage, adapted from Garcia Borboroglu and Boersma (2013). Panels (B–F) show sector-level summaries for the Weddell Sea, Bellingshausen–Amundsen Seas, Ross Sea, Western Pacific Ocean, and Indian Ocean sectors, respectively. Within each sector panel, rows show MHW intensity (INT), MHW duration (DUR), and sea-ice concentration (SIC), and columns show life-cycle stages: chick rearing (CR), fledging (FL), moulting (MO), migration (MI), settlement (SE), and eggs (EG). OISST and OSTIA are shown separately. Grey shading indicates relative values rescaled from 0 to 1 within each dataset and metric for visualisation, with darker shading representing higher values. Numerical values reported in the Results refer to the original, unscaled environmental metrics. Coloured outlines correspond to the life-cycle stage colours shown in panel (A). The penguin image at the centre of panel (A) is a publication-licensed stock illustration from Canva (Canva for Education), assembled by the author and used under the Canva Content License Agreement for online or electronic publication and non-commercial purposes.

#### 3.5.2 Emperor penguins

Emperor penguins follow a contrasting annual cycle, with fledging and moulting in summer, foraging and settlement in late summer to autumn, egg laying and incubation through winter, and chick rearing from late winter into early summer (Figure 5A; Garcia Borboroglu and Boersma, 2013; Trathan, Wienecke, et al., 2020). Within 100 km of emperor colonies, mean MHW days per half-month peaked during moulting in OISST (0.56 days) and fledging in OSTIA (1.31 days). Mean MHW intensity peaked during fledging in OISST (1.02 °C) and moulting in OSTIA (0.66 °C). Regional patterns further highlighted these cross-dataset differences (Figure 5B–F). In OISST, MHW days peaked during moulting in four of the five sectors, with the highest value occurring during foraging in Bellingshausen–Amundsen (0.65 days). In OSTIA, maxima occurred during either fledging or moulting, with the highest value during fledging in the western Pacific (1.62 days). MHW intensity consistently peaked during fledging across all five sectors in OISST and during moulting in OSTIA, reaching sector-level maxima in the Weddell Sea (1.13 ◦C) and Indian Ocean (0.79 ◦C), respectively. SIC anomalies were positive across all life-cycle stages in OISST, peaking during moulting at the species level (0.052). OSTIA anomalies were generally close to zero or slightly negative, with the highest positive sector-level anomaly occurring during foraging in the Weddell Sea (0.025).

**Figure 5.**
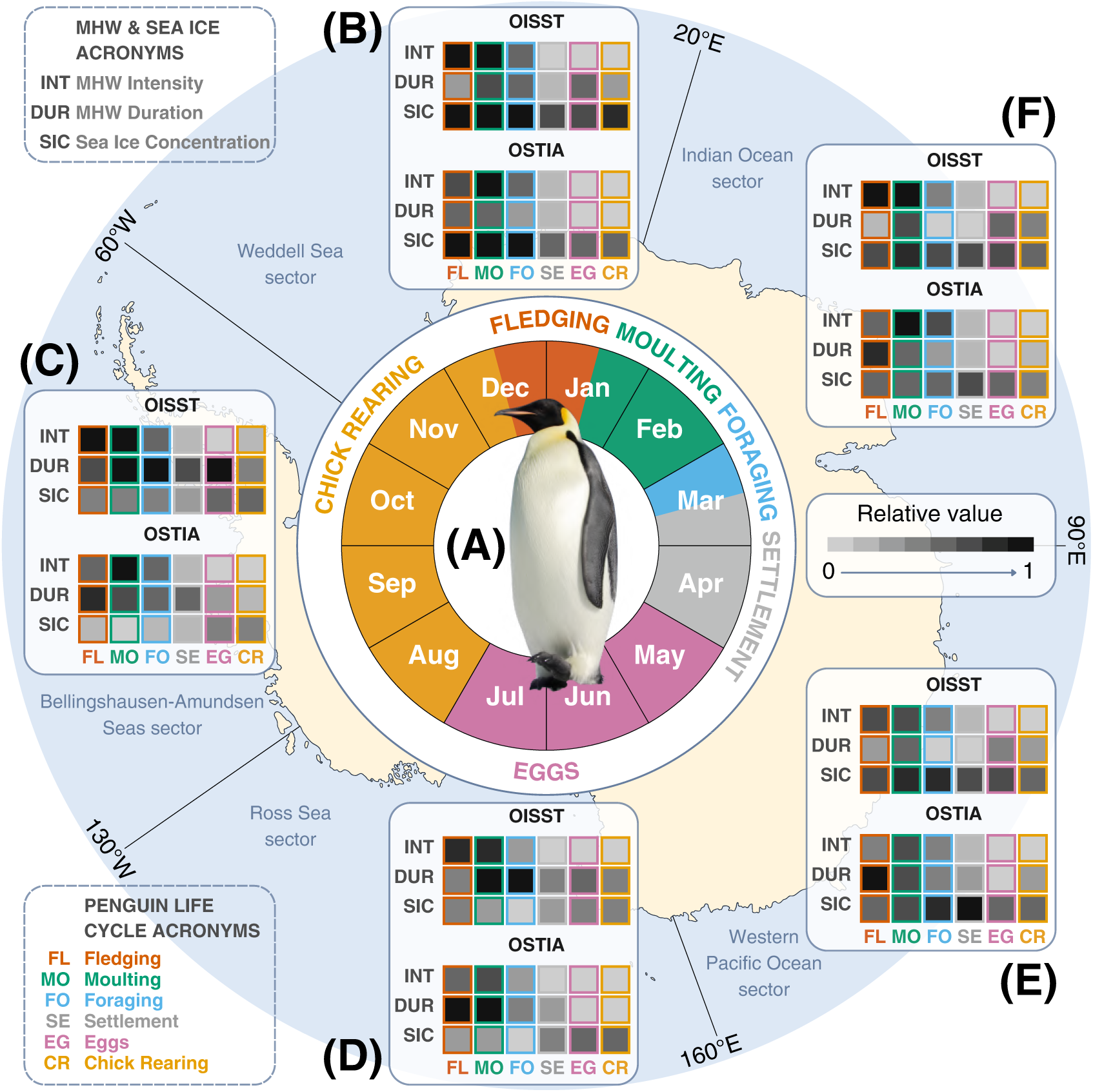
Half-month life-cycle exposure of emperor penguin colonies to marine heatwave and sea-ice conditions across Antarctic sectors. Panel (A) shows the emperor annual life-cycle wheel used to assign each half-month to a biological stage, adapted from Garcia Borboroglu and Boersma (2013) and Trathan, Wienecke, et al. (2020). Panels (B–F) show sector-level summaries for the Weddell Sea, Bellingshausen–Amundsen Seas, Ross Sea, Western Pacific Ocean, and Indian Ocean sectors, respectively. Within each sector panel, rows show MHW intensity (INT), MHW duration (DUR), and sea-ice concentration (SIC), and columns show life-cycle stages: fledging (FL), moulting (MO), foraging (FO), settlement (SE), eggs (EG), and chick rearing (CR). OISST and OSTIA are shown separately. Grey shading indicates relative values rescaled from 0 to 1 within each dataset and metric for visualisation, with darker shading representing higher values. Numerical values reported in the Results refer to the original, unscaled environmental metrics. Coloured outlines correspond to the life-cycle stage colours shown in panel (A). The penguin image at the centre of panel (A) is a publication-licensed stock illustration from Canva (Canva for Education), assembled by the author and used under the Canva Content License Agreement for online or electronic publication and non-commercial purposes.

### 3.6 Major Southern Ocean MHWs differed in timing and spatial extent

A total of 46 aggregate Southern Ocean MHWs were detected in OISST and 37 in OSTIA (Supplementary Tables 3 and 4). The ten highest-ranked events in each dataset were substantially longer and more spatially extensive than lower-ranked events (Figure 6). Mean duration was 101.5 versus 13.4 days in OISST and 88.0 versus 15.7 days in OSTIA. Mean peak footprints of major events covered 19.0% and 26.9% of the Southern Ocean domain, respectively, compared with 9.9% and 12.7% for lower-ranked events. Corresponding major MHWs were identified during 2016–2017, 2019–2020, 2023, 2024 and 2025, despite differences in event boundaries and duration. The greatest temporal overlap occurred in 2024, spanning 150 days (88.2% of the shorter event).

**Figure 6.**
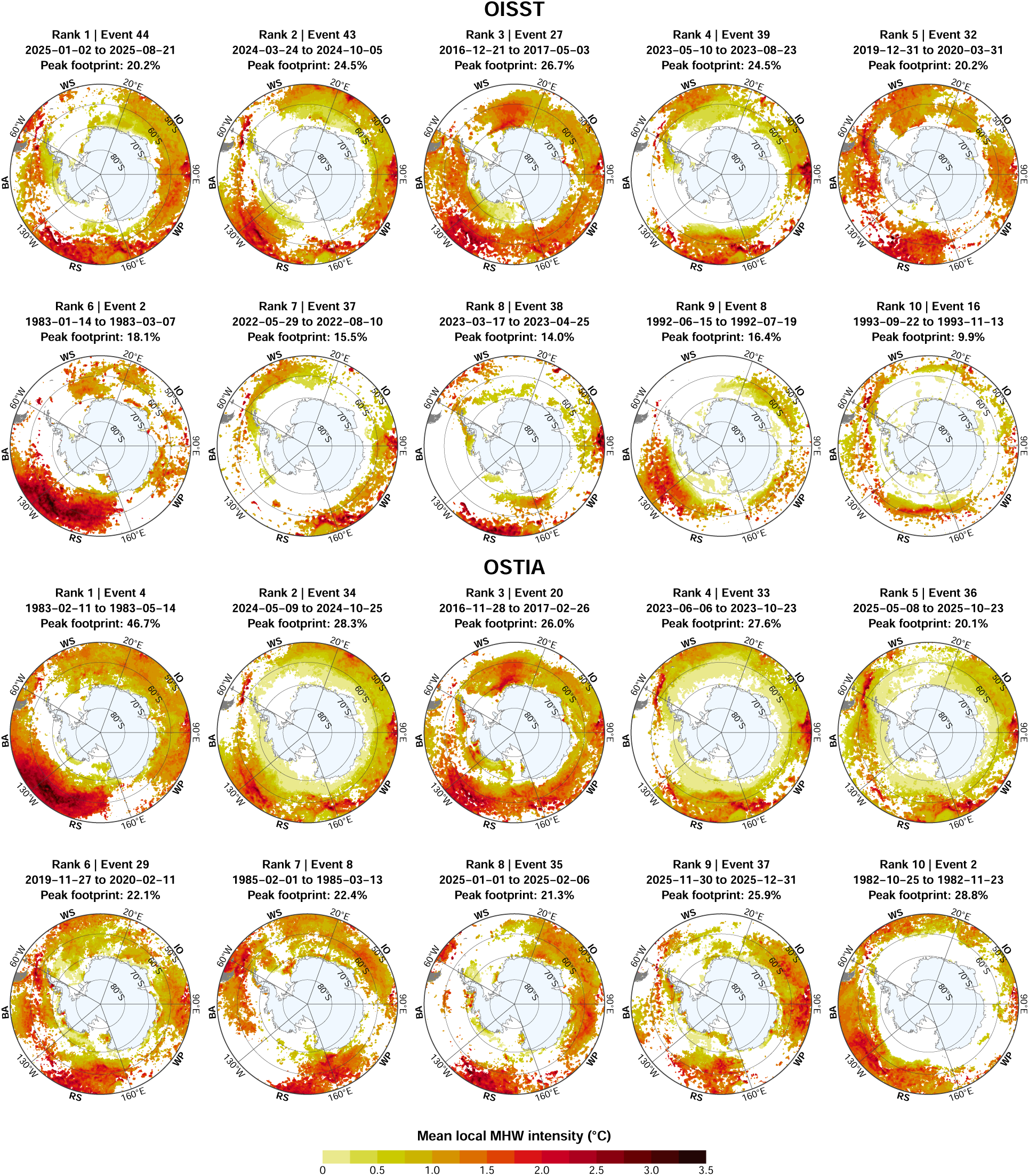
Spatial patterns of the 10 highest-ranked aggregate Southern Ocean marine heatwave events in OISST and OSTIA. The upper two rows show OISST events and the lower two rows show OSTIA events, ordered by cumulative area-weighted MHW burden within each dataset. Each panel reports the event rank, event number, start and end dates, and maximum percentage of the Southern Ocean domain affected during the event. Coloured grid cells show the mean local MHW intensity over the aggregate-event period, while uncoloured cells indicate areas outside the detected event footprint. Antarctic sectors are labelled as the Weddell Sea (WS), Indian Ocean (IO), western Pacific (WP), Ross Sea (RS), and Bellingshausen–Amundsen Seas (BA).

The highest-ranked events differed between datasets. The leading OISST event occurred from January to August 2025, whereas the leading OSTIA event occurred from February to May 1983 and reached the largest peak footprint in either dataset (46.7%). The corresponding 1983 OISST event ranked sixth, with a smaller peak footprint (18.1%) but the highest mean active intensity among OISST events (1.81 °C). Both events shared a high-intensity core across the Bellingshausen–Amundsen and Ross Sea sectors, despite differences in spatial extent (Figure 6). Five of the ten major events in each dataset began during the 2020s. Earlier major events were also evident, including two from the 1990s in OISST and three from the 1980s in OSTIA.

### 3.7 Spatiotemporal overlap between major MHWs and adverse penguin demo-graphic events

Four of the eleven documented adverse demographic events spanning 1985–2022 overlapped temporally with a top-10 Southern Ocean MHW, yielding six dataset-specific matches (Figures 7 and 8). At Pointe Géologie, unusually low adult survival in emperor penguins in 1985 coincided with the rank-7 OSTIA MHW (1 February–13 March). The entire 41-day MHW fell within the annual ecological observation window. The nearest active grid cell was approximately 3 km from the colony, with 36 MHW days recorded at that location. Within 100 km, affected grid cells averaged 29.1 MHW days and a mean intensity of 0.89 ◦C. The longest temporal overlap occurred during the rank-3 MHW of 2016–17 at Île des Pétrels, spanning 70 days in OISST and 91 days in OSTIA (58.3% and 75.8% of the ecological observation window, respectively). During the shared dates, local MHW activity occurred within 250 km on 53 and 70 days, respectively, but was absent within 100 km in both datasets. Mean SIC anomalies were strongly positive, reaching 0.70 in OISST and 0.56 in OSTIA within 100 km, and 0.44 and 0.32 within 250 km, respectively.

**Figure 7.**
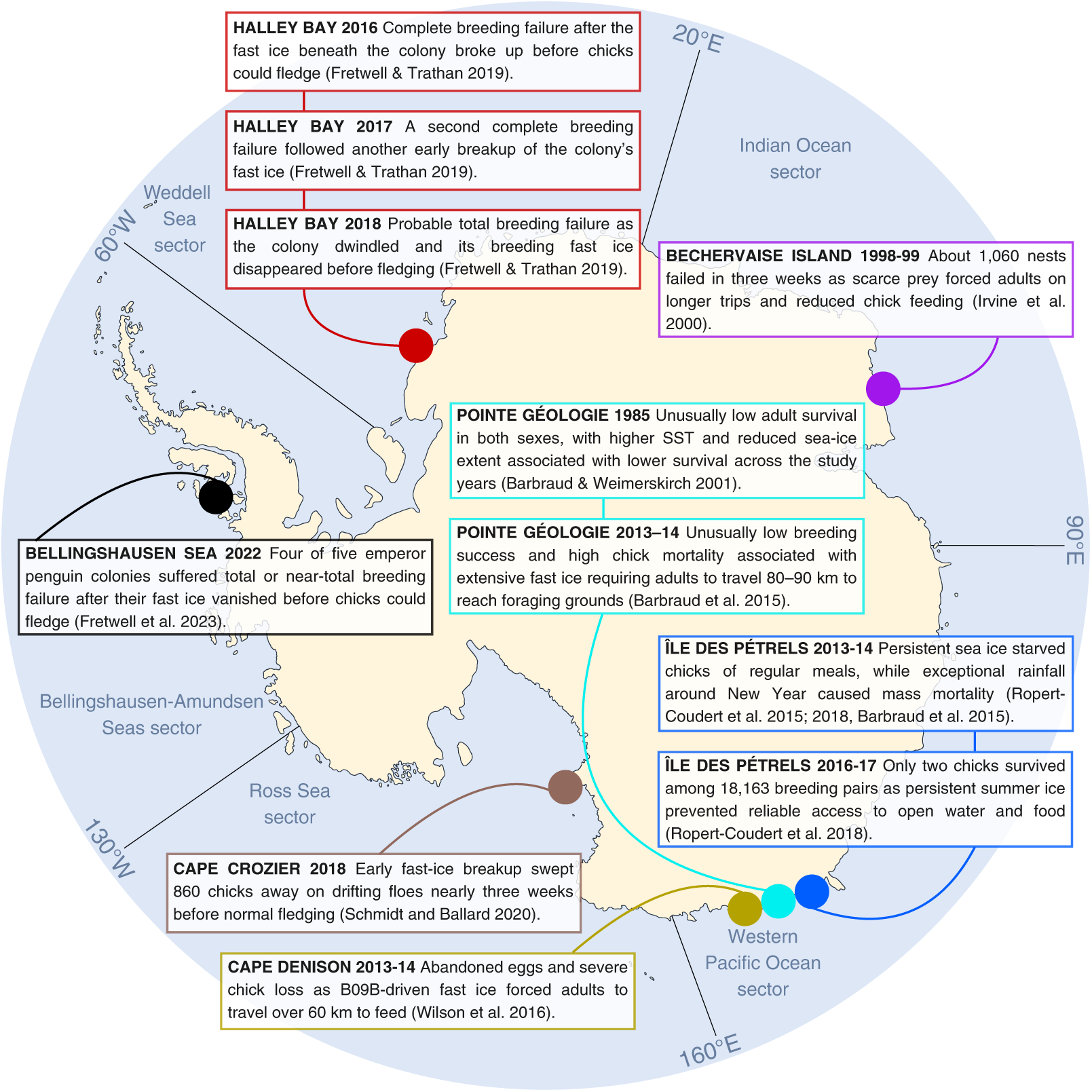
Locations and reported characteristics of 11 literature-documented adverse penguin demographic events identified within the 1982–2025 study period. Coloured circles mark seven focal locations associated with four Adélie penguin and seven emperor penguin records reported between 1985 and 2022. Text boxes summarise reported demographic outcomes and associated environmental pressures, including reduced prey availability, persistent sea ice, extreme rainfall, iceberg-associated fast-ice persistence, premature loss of breeding fast ice and unusually low adult survival. Repeated records at Halley Bay, Île des Pétrels and Pointe Géologie are shown separately. Antarctic sectors are labelled as the Weddell Sea, Indian Ocean, western Pacific, Ross Sea and Bellingshausen–Amundsen Sea.

**Figure 8.**
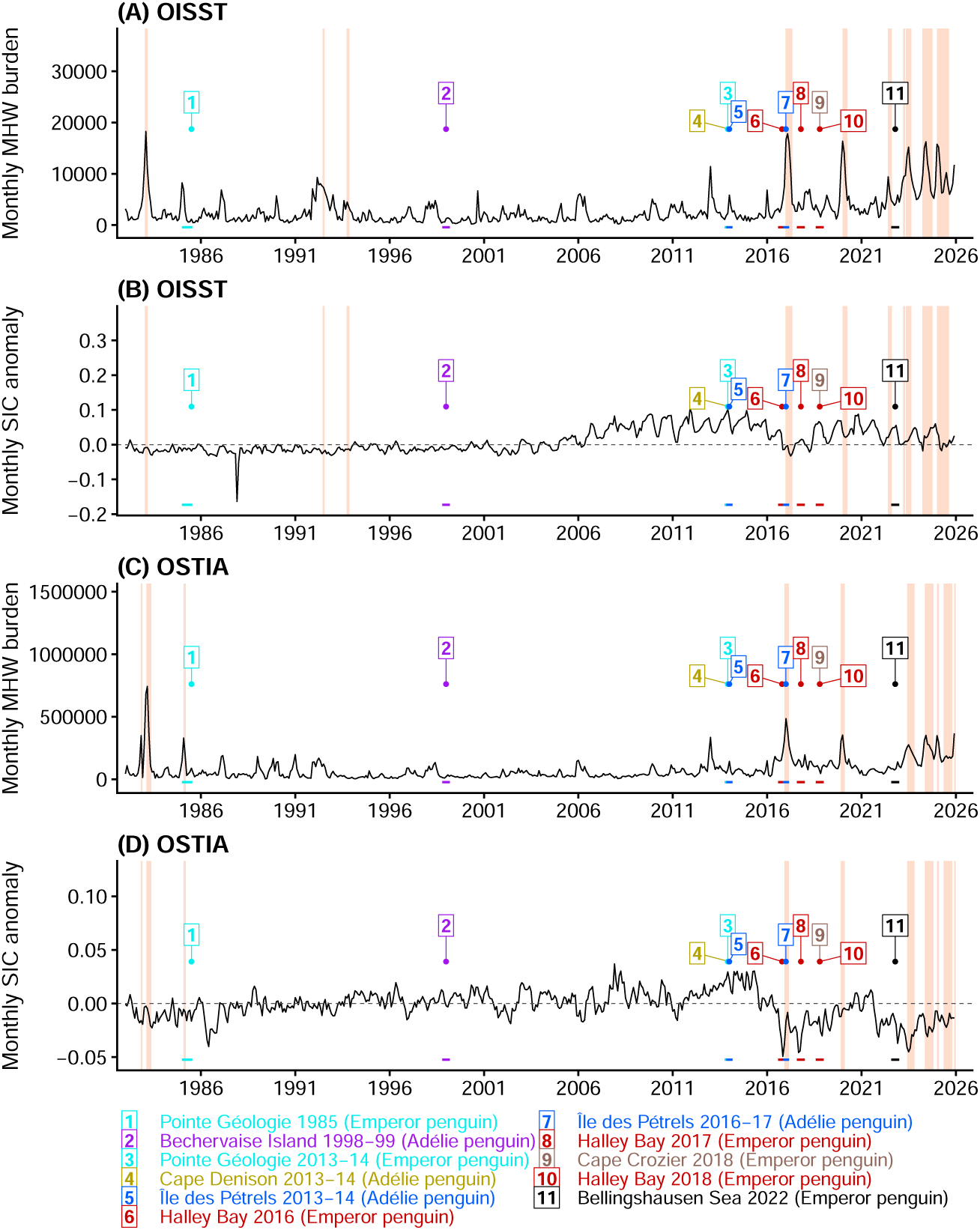
Temporal correspondence between major Southern Ocean marine heatwaves, sea-ice variability, and literature-documented adverse penguin demographic events during 1982–2025. Panels (A) and (B) show monthly aggregate MHW burden and monthly area-weighted SIC anomalies from OISST, respectively, while panels (C) and (D) show the corresponding OSTIA time series. Pale red shading marks the 10 highest-ranked aggregate MHW events in each dataset. Numbered markers identify 11 documented adverse demographic events, including four involving Adélie penguins and seven involving emperor penguins, with matching coloured bars indicating their ecological windows. The calendar year was used as an approximate ecological window for the 1985 adult survival record. The event key lists the corresponding colony or region, year or breeding season, and penguin species. Dashed horizontal lines in the SIC panels indicate zero anomaly.

The same major MHW overlapped the 2016 Halley Bay emperor penguin breeding failure for 11 days in OISST and 34 days in OSTIA. Although active MHW grid cells occurred within approximately 55 and 3 km of the colony, respectively, during the full MHW periods, neither dataset detected activity within 250 km during the shared dates. SIC anomalies were spatially mixed and near zero in OISST but predominantly negative in OSTIA (−0.19 and −0.08 within 100 and 250 km, respectively). Similarly, the 2022 Bellingshausen Sea breeding failure overlapped the rank-7 OISST MHW for ten days, without local MHW activity within 250 km during the shared dates. Mean SIC anomalies were positive within both 100 km (0.17) and 250 km (0.14). The remaining seven demographic records showed no temporal overlap with a top-10 MHW in either dataset.

## 4 Discussion

### 4.1 Southern Ocean marine heatwave trends and dataset uncertainty

Increasing total annual MHW days emerged as the most consistent feature of Southern Ocean change, whereas trends in frequency and mean intensity were weaker or more dataset-dependent. This contrasts with the global increase in MHW frequency reported by Oliver et al. (2018) and is consistent with declining frequency in parts of the Southern Ocean (Peal, Worsfold, and Good, 2023). Gurumoorthi and Luis (2025) and Gurumoorthi and Luis (2026) similarly reported declining circumpolar MHW frequency over longer periods but increasing frequency and annual MHW days in recent decades. These heterogeneous surface trends occur despite substantial ocean heat accumulation, with the Southern Ocean accounting for approximately 36% of the global upper-2000 m ocean heat content increase since 1960 (Schuckmann et al., 2024). Collectively, these findings demonstrate that basin-scale warming does not necessarily translate into uniform increases in MHW occurrence or intensity.

Although OISST and OSTIA identified several corresponding major MHWs, differences in event timing and spatial extent remained substantial. Across seven corresponding event pairs, restricting the comparison to shared dates increased the median spatial correlation of local MHW intensity from 0.77 to 0.87 and reduced the mean absolute error from 0.21 ◦C to 0.18 ◦C (Figure 9A,B). Differences in event timing therefore appear to explain part of the disagreement. Nevertheless, spatial footprint overlap remained limited (Figure 9C), with OSTIA generally identifying broader footprints and lower local intensities. Similar discrepancies between satellite SST products have been reported elsewhere (Peal, Worsfold, and Good, 2023; Zhang, Zhao, Han, et al., 2024; Yao et al., 2026). Such differences are particularly relevant in polar waters, where sea ice influences SST reconstruction and MHW detection. Zhang, Zhao, Dai, et al. (2025) found substantial differences between OISST and OSTIA in the Arctic that persisted after accounting for spatial resolution. Differences in SST variability, reconstruction methods and sea-ice treatment may similarly contribute to our Southern Ocean findings, although their individual contributions remain unresolved. Agreement in the occurrence of major MHWs therefore does not necessarily imply equivalent estimates of their spatial extent or long-term evolution, both of which are important when assessing colony-scale environmental exposure.

**Figure 9.**
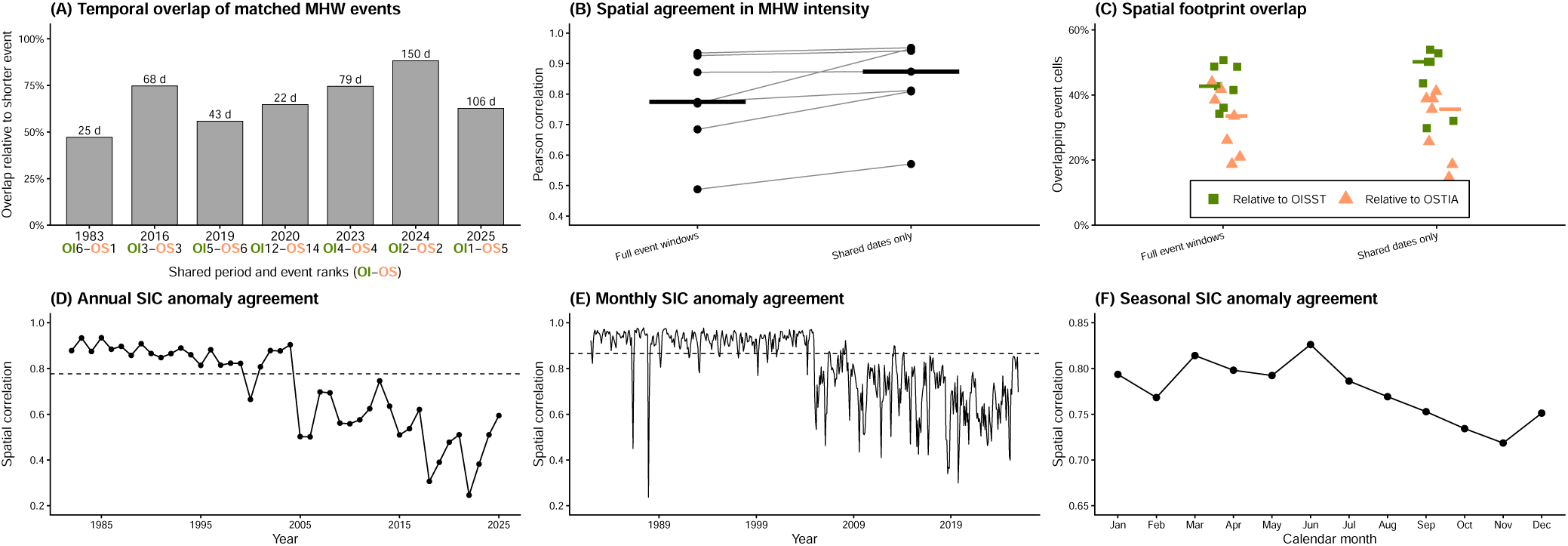
Spatial agreement between OISST and OSTIA for seven corresponding major Southern Ocean marine heatwave events. Panels (A) and (B) compare spatial correlations and mean absolute errors in local MHW intensity for the full event durations and for dates shared by each event pair. Panel (C) shows spatial overlap between event footprints. Panels (D) and (E) compare annual and monthly sea-ice concentration anomaly distributions between OISST and OSTIA. Panel (F) shows how cross-dataset agreement varies by calendar month.

### 4.2 Antarctic sea-ice variability and dataset uncertainty

Antarctic sea-ice extent increased between 1979 and 2013 despite regional declines in the Bellingshausen–Amundsen Seas (Parkinson, 2014), before decreasing by approximately 2.03 million km^2^ between 2014 and 2017 (Simmonds and Li, 2021). Against this background, our analysis revealed contrasting long-term SIC trends between OISST and OSTIA despite relatively strong agreement in annual and monthly anomaly distributions (Figure 9D,E). The decline in spatial correlation from 2005 coincided with a transition in the OISST sea-ice input from NASA to the operational NCEP product. Fan et al. (2025) identified an abrupt increase of approximately two percentage points in Southern Hemisphere sea-ice fraction in OISST in January 2005, which was absent from other products. This transition may partly explain the reduced agreement and predominantly positive long-term SIC trends in OISST, although its contribution was not quantified here. Cross-dataset differences were also seasonally structured, with the largest monthly errors during October–December and the weakest correlation in November (Figure 9F). Differences in observations and processing methods, particularly near the ice edge, may contribute to this variability (Zhang, Xu, et al., 2021; Steele and Dickinson, 2016; Williams, Wang, and Counillon, 2026). These uncertainties are ecologically relevant because they coincide with important breeding and chick-rearing periods for both penguin species.

Sea-ice representation also has implications for MHW detection and interpretation. Fernández-Barba et al. (2024) reported that annual MHW days approximately doubled following the post-2015 Southern Ocean sea-ice decline, but excluded regions with mean SIC exceeding 20% because of uncertainties in SST-based MHW detection. Recent modelling by Schmaltz et al. (2026) further illustrates the physical coupling between sea ice and MHW development, identifying early sea-ice retreat, reduced surface albedo and mixed-layer shoaling as key contributors to the 2016–2017 Weddell Sea MHW. Given the importance of ice-influenced waters to Antarctic penguins and the pronounced regional and seasonal variability in Antarctic sea ice (Simmonds and Li, 2021), accounting for dataset uncertainty is essential when assessing environmental change around penguin colonies.

### 4.3 Major Southern Ocean marine heatwaves amid record ocean warming

The recent prominence of major Southern Ocean MHWs coincides with unprecedented global ocean heat accumulation. Upper-2,000 m ocean heat content (OHC) reached successive annual records from 2017 to 2025, with a further increase of 23 ± 8 ZJ in 2025 (Cheng and Zhu, 2018; Cheng, Zhu, et al., 2019; Cheng, Abraham, Zhu, et al., 2020; Cheng, Abraham, Trenberth, Fasullo, Boyer, Locarnini, et al., 2021; Cheng, Abraham, Trenberth, Fasullo, Boyer, Mann, Zhu, Wang, Locarnini, Li, Zhang, Tan, et al., 2022; Cheng, Abraham, Trenberth, Fasullo, Boyer, Mann, Zhu, Wang, Locarnini, Li, Zhang, Yu, et al., 2023; Cheng, Abraham, Trenberth, Boyer, et al., 2024; Cheng, Abraham, Trenberth, Reagan, et al., 2025; Pan et al., 2026). This period also coincided with the post-2015 Antarctic sea-ice decline and increasing Southern Ocean MHW activity (Fernández-Barba et al., 2024). Five of the ten highest-ranked MHWs in each dataset began during the 2020s, with corresponding events identified in 2019–2020, 2023, 2024 and 2025 (Figure 6). The 2019–2020 event also coincided with terrestrial Antarctic heatwaves (Robinson et al., 2020), placing these marine extremes within a broader period of exceptional warmth.

Recent events elsewhere illustrate the geographical and temporal diversity of marine thermal extremes. Chen et al. (2021) documented a 20-month MHW in the Northeast Pacific during 2019–2020, with regional SST anomalies exceeding 2 °C. Feng et al. (2026) reported substantial warming across the south-central Pacific during 2023–2024, with SST anomalies reaching 1.18 °C and upper-2,000 m OHC reaching 15.83 ZJ. Within Antarctica, Wang et al. (2026) identified a Category IV MHW in the eastern Ross Sea during summer 2022–2023, with local SST anomalies reaching approximately 2.5 °C. Although this regional event did not directly coincide with our seventh- and eighth-ranked OISST events, which showed substantial Ross Sea activity before and after that summer (Figure 6; Supplementary Table 3), it illustrates that exceptional regional intensity does not necessarily translate into exceptional circumpolar spatial extent.

The highest-ranked OISST event persisted from January to August 2025, coinciding with record global OHC and widespread historical maxima in Southern Ocean heat storage (Pan et al., 2026). Nevertheless, the highest-ranked OSTIA event occurred in 1983, demonstrating that substantial thermal extremes also occurred earlier in the observational record. Although ocean heat accumulation does not directly determine surface MHW occurrence, sustained warming may favour prolonged thermal extremes. For Antarctic penguins inhabiting cold, seasonally ice-influenced ecosystems, the ecological relevance of these events depends on their geographical proximity, timing and potential consequences for prey availability, foraging opportunities and reproductive success.

### 4.4 Ocean warming through the lens of Adélie and emperor penguins

#### 4.4.1 Contrasting environmental exposures

The generally higher composite exposure of Adélie colonies appears to reflect differences in geographical distribution and the environmental components contributing to the exposure index. Emperor colonies are distributed relatively widely around the Antarctic coastline, whereas many highly exposed Adélie colonies are concentrated along the western Antarctic Peninsula and nearby regions (Figure 2). The species-level contrast was particularly pronounced in OISST, where differences were primarily associated with MHW frequency and total annual MHW days, despite emperor colonies showing greater sea-ice change (Supplementary Figure 1). This geographical dependence is consistent with Forcada and Trathan (2009), who emphasised the importance of regional oceanographic conditions and sea-ice variability for Antarctic penguin populations. Liu et al. (2026) also identified declining summer foraging habitat suitability for Adélie penguins in the northwestern Antarctic Peninsula during 1993–2020, with SST emerging as a major environmental predictor. Although their analysis did not directly examine MHWs, it provides ecological context for the elevated thermal exposure identified around Adélie colonies in this region.

The weaker cross-dataset agreement for emperor colonies may partly reflect their association with more extensively ice-covered coastal environments. Unlike Adélie penguins, emperor penguins breed during winter and depend strongly on stable landfast ice. SST estimation in these ice-influenced waters is subject to additional uncertainties (Zhang, Zhao, Dai, et al., 2025; Schmaltz et al., 2026), which may contribute to the greater dataset sensitivity of emperor colony exposure estimates. Nevertheless, lower composite exposure should not be interpreted as lower ecological vulnerability. Whereas emperor penguins depend on the persistence of breeding fast ice, Adélie penguins breed on ice-free coastal terrain but remain sensitive to changes in marine habitat suitability and prey availability (Forcada and Trathan, 2009; Liu et al., 2026; Quilestino-Olario, 2026). Our exposure index therefore describes contrasting environmental changes around colonies rather than differences in population risk.

#### 4.4.2 Regional hotspots and geographical disparities in colony exposure

The consistently elevated colony exposure in the Bellingshausen–Amundsen sector reflects the pronounced geographical asymmetry of environmental change around Antarctica (Figure 3; Supplementary Figure 2). However, the environmental components contributing to this hotspot differed between species and datasets. Elevated MHW frequency, total annual MHW days and mean intensity were consistently prominent for Adélie colonies, whereas emperor colony exposure was more strongly associated with sea-ice change in OISST and with a combination of MHW and sea-ice components in OSTIA. A shared regional hotspot therefore does not necessarily indicate identical environmental pressures on neighbouring penguin populations. The prominence of this sector is consistent with the broader climatic asymmetry between West and East Antarctica, including historical warming over West Antarctica and the influence of regional ocean–atmosphere interactions and large-scale circulation variability (Bromwich et al., 2013; Jun et al., 2020). Nevertheless, the reversal of some West Antarctic atmospheric temperature trends after 2000 highlights the importance of considering multidecadal regional variability rather than assuming continuous warming (Xin et al., 2023).

The comparatively lower exposure in the remaining sectors further illustrates the geographical heterogeneity of environmental change. Ross Sea Adélie colonies generally exhibited negative standardised MHW frequency and total annual MHW days, whereas Weddell Sea colonies showed more variable patterns. Such regional differences highlight how circumpolar assessments can obscure environmental changes occurring near individual colonies. Projected changes in Ross Gyre circulation could further enhance subsurface warming along the Amundsen Sea continental shelf (Gómez-Valdivia et al., 2023), although these projections do not directly explain the satellite-era surface patterns identified here. Understanding how regional oceanographic changes interact with species-specific habitat requirements will therefore be important for determining the ecological consequences of elevated exposure in Bellingshausen–Amundsen and elsewhere around Antarctica.

#### 4.4.3 Life-cycle exposure and ecological sensitivity

The ecological consequences of MHWs and sea-ice anomalies may differ according to the timing of environmental extremes within penguin annual cycles. The elevated MHW intensity during fledging in Adélie penguins and during fledging or moulting in emperor penguins (Figures 4 and 5) identifies periods of potentially greater thermal exposure rather than demonstrated ecological sensitivity. For both species, fledging marks the transition towards independent marine foraging (Kooyman, 2002; Hinke, Watters, et al., 2020), during which changes in ocean temperature and sea-ice conditions may influence prey distribution and accessibility (Emmerson et al., 2015; Watanabe et al., 2020). Relationships between Adélie penguin population dynamics, sea-ice variability and prey availability are well documented (Forcada, Trathan, et al., 2006; Hinke, Salwicka, et al., 2007; Trivelpiece et al., 2011), but their direction and magnitude may differ regionally. While reduced sea-ice extent has been associated with longer foraging trips and lower krill abundance along the western Antarctic Peninsula (Fraser and Hofmann, 2003), these relationships do not necessarily apply to the Ross Sea or East Antarctica. At Pointe Géologie, for example, Adélie penguin breeding success and diving performance showed an optimum at intermediate sea-ice concentrations (Le Guen et al., 2018).

For emperor penguins, sea-ice conditions additionally determine the availability and stability of breeding and moulting habitats. Premature breakup of landfast ice can compromise breeding success before chicks are ready to fledge (Jenouvrier, Barbraud, Weimerskirch, and Caswell, 2009; Trathan, Fretwell, and Stonehouse, 2011; Foster-Dyer et al., 2026), whereas extensive ice cover may restrict adult access to foraging grounds and negatively affect survival, particularly in males (Jenouvrier, Barbraud, and Weimerskirch, 2005; Jenouvrier, Barbraud, Weimerskirch, and Caswell, 2009). During moulting, emperor penguins depend on stable ice platforms while fasting and replacing their plumage (Foster-Dyer et al., 2026; Fretwell, 2026). Elevated MHW intensity during this period does not necessarily indicate direct thermal stress, as anomalously warm seawater does not imply correspondingly high atmospheric temperatures. Potential consequences may instead arise through changes in the availability or stability of moulting habitat, which cannot be resolved from SIC anomalies alone.

#### 4.4.4 Environmental extremes and adverse demographic outcomes

The 2016–2017 season illustrates how widespread marine warming can coincide with contrasting local sea-ice conditions and demographic outcomes. Unusually low sea-ice extent and elevated ocean temperatures were documented in the Weddell Sea (Turner et al., 2020), while Prydz Bay experienced anomalously warm surface waters, extensive sea-ice reduction and enhanced ice-shelf melting (Aoki et al., 2022). In contrast, the Adélie penguin colony at Île des Pétrels experienced almost complete breeding failure amid persistent sea ice and the absence of a nearby polynya (Ropert-Coudert, Kato, Shiomi, et al., 2018). Grounded icebergs following the 2010 Mertz Glacier Tongue calving favoured local sea-ice retention (Quilestino-Olario et al., 2026), while unusually warm conditions contributed to the development of soft, slush-like ice that impeded penguin movement and access to foraging grounds. Our positive SIC anomalies and nearby MHW detections are consistent with the coexistence of these contrasting environmental conditions. Interestingly, similarly extensive breeding failure occurred at Île des Pétrels in 2013–2014 without temporal overlap with any of our major circumpolar MHWs, highlighting the importance of sea-ice properties and local environmental processes beyond MHW occurrence alone.

The historical demographic records further demonstrate the importance of spatial proximity. The unusually low emperor penguin adult survival at Pointe Géologie in 1985 (Barbraud and Weimerskirch, 2001) coincided with a major OSTIA MHW extending to within approximately 3 km of the colony. Conversely, temporal overlap during the 2016 Halley Bay and 2022 Bellingshausen Sea breeding failures was not accompanied by local MHW activity within 250 km during the shared dates. Although these cases provide contrasting examples of environmental conditions associated with adverse demographic outcomes, neither temporal coincidence nor spatial proximity establishes causality. Resolving the ecological consequences of MHWs will require colony-specific environmental observations, penguin movement data and long-term demographic records encompassing the full range of variation in breeding success and survival, including potential delayed responses to environmental extremes.

### 4.5 Limitations and future directions

Several limitations should be considered when interpreting colony-level environmental exposure. Differences in spatial resolution, SST reconstruction and sea-ice treatment between OISST and OSTIA introduce uncertainty into estimated environmental changes, particularly in ice-influenced waters. The 100 and 250 km buffers represent colony-proximate environmental conditions rather than the actual exposure of individual penguins, whose movements and foraging ranges vary among species, colonies and life-cycle stages. Similarly, fixed seasonal windows do not capture regional and interannual variations in breeding phenology.

The composite exposure index describes environmental change rather than ecological vulnerability or demographic consequences. SIC anomalies also cannot resolve important sea-ice characteristics, including thickness, consistency, landfast-ice stability, breakup timing and polynya accessibility. Our historical analysis was restricted to a limited number of documented adverse demographic events and did not assess the full range of variation in breeding success and survival or potential delayed responses to environmental extremes. Future studies integrating penguin tracking, long-term demographic records, prey distributions and higher-resolution ocean–sea-ice observations would help address these limitations and distinguish the ecological consequences of marine warming from those of changing sea-ice conditions.

Despite these limitations, our findings reveal widespread increases in total annual MHW days across the Southern Ocean and geographically uneven environmental exposure around Antarctic penguin colonies. The identification of Bellingshausen–Amundsen as the principal regional hotspot, together with contrasting life-cycle exposure patterns and local conditions during major MHWs, highlights the importance of moving beyond circumpolar averages. Linking the geographical proximity and timing of marine extremes to species-specific ecological requirements will be essential for understanding how Antarctic penguins respond to a changing Southern Ocean.

## 4.6 Acknowledgements

We thank the ITCC (IT Center University of Cologne) for providing compute resources on the DFG-funded HPC (High Performance Computing) system RAMSES (Research Accelerator for Modeling and Simulation with Enhanced Security) as well as support (DFG funding number: INST 216/512-1 FUGG). We also thank Martin Melles (Institute of Geology and Mineralogy, University of Cologne) for facilitating access to these computational resources through his project account. We are grateful to colleagues at the 12th International Penguin Conference (IPC12) for the stimulating scientific exchanges, particularly to Alistair Hobday for his insightful presentation on marine heatwaves, which provided inspiration for this research.

## 4.7 Author contributions

RQO: Conceptualization, Data curation, Formal analysis, Investigation, Methodology, Software, Visualization, Writing – original draft, Writing – review & editing. YRC, AK: Conceptualization, Methodology, Supervision, Writing – original draft, Writing – review & editing. SB, BW: Conceptualization, Methodology, Funding acquisition, Project administration, Supervision, Writing – original draft, Writing – review & editing.

## Data availability

The datasets presented in this study can be found in online repositories. OSTIA data are available through the Copernicus Marine Service (10.48670/moi-00165), and NOAA OISST v2.1 data are available through the Physical Sciences Laboratory. Penguin colony data were obtained from the Mapping Application for Penguin Populations and Projected Dynamics (MAPPPD v5.0).

## Funding

The authors declare that financial support was received for the research, authorship, and/or publication of this article. RQO was supported by the Deutscher Akademischer Austauschdienst (DAAD; 57698564), the Graduate School of Geosciences (GSGS) at the Universität zu Köln (GSGS-2026A-T07), and the Deutsche Forschungsgemeinschaft (DFG) through the Priority Programme SPP 1158 “Antarctic Research”.

## Competing interests

The authors declare that the research was conducted in the absence of any commercial or financial relationships that could be construed as a potential conflict of interest.

## Notes

### Competing Interest Statement

The authors have declared no competing interest.

