## Supplementary Figures and Tables for "Penguins, proximity, perils: recent Southern Ocean warming exposes emperor and Adélie penguin colonies to marine heatwaves and sea-ice change"

Supplementary Material

### 1 Supplementary Figures

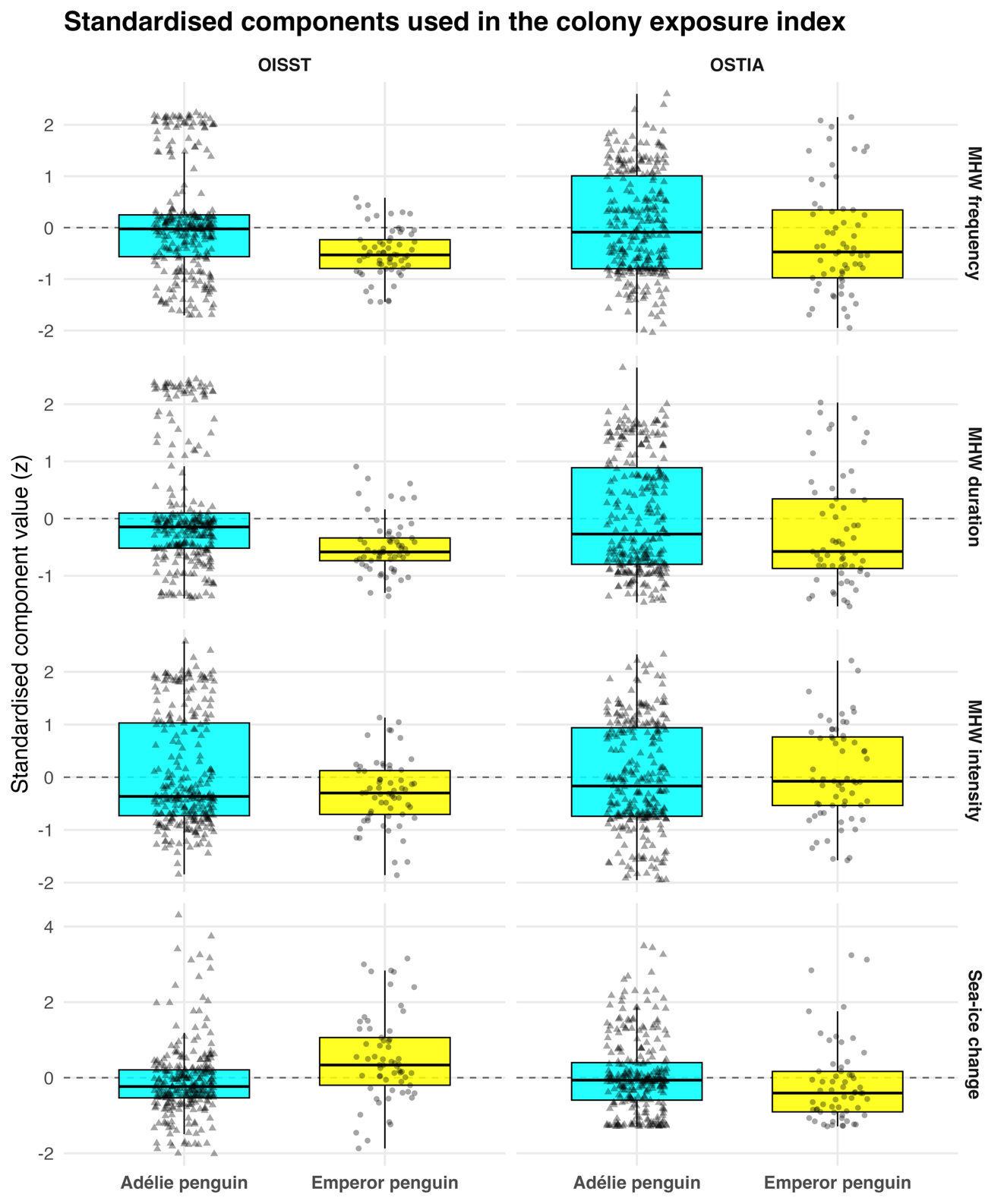

**Supplementary Figure 1.** Standardised components contributing to the colony exposure index for current Adélie and Emperor penguin colonies in OISST and OSTIA. Boxplots and individual colony values show the distributions of standardised marine heatwave frequency, total annual duration, annual mean intensity, and sea-ice change components within 100 km of each colony. Positive values indicate colonies above the dataset-wide mean for a given component, whereas negative values indicate below-average values.

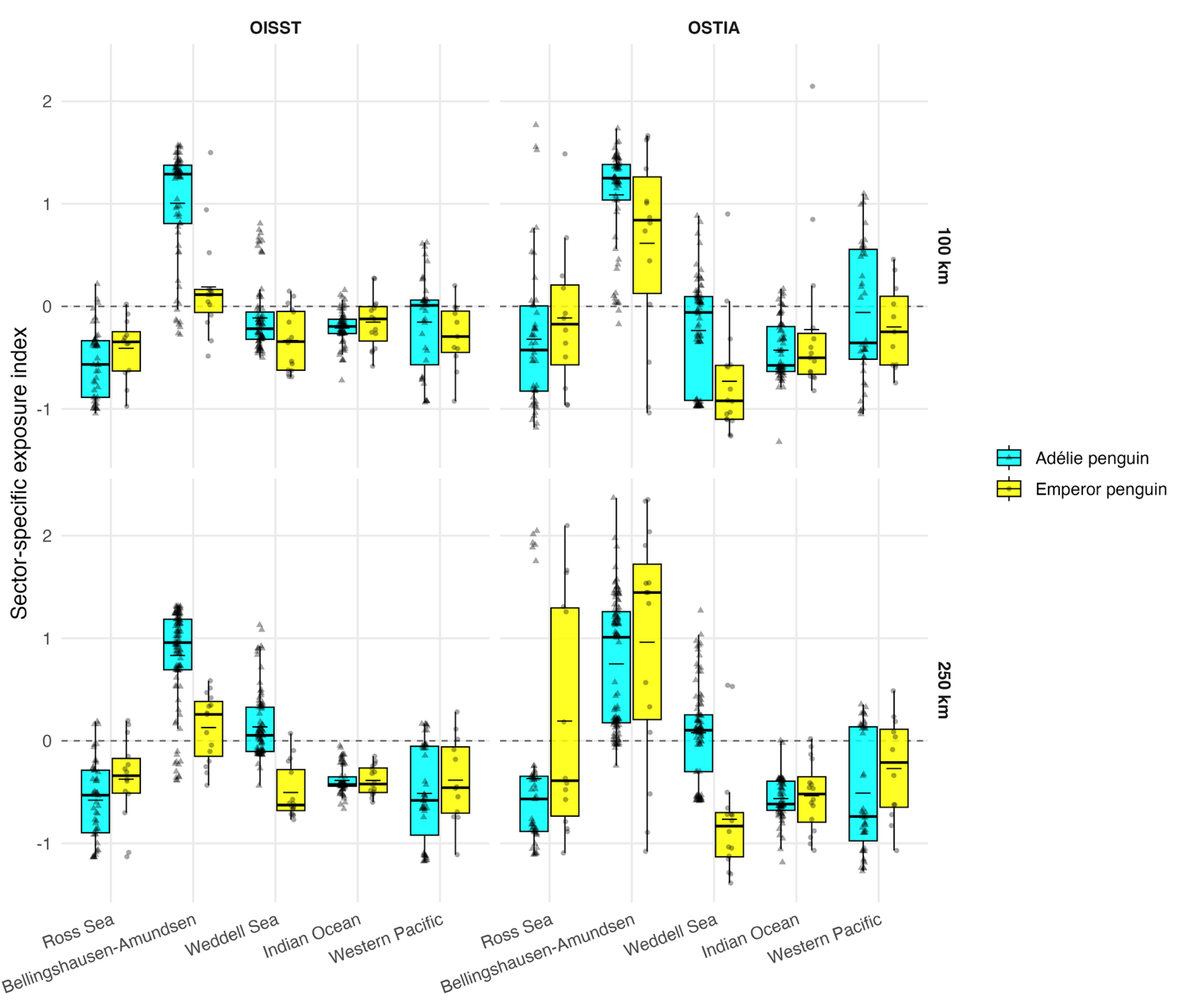

**Supplementary Figure 2.** Sector-specific exposure index distributions for Adélie and Emperor penguin colonies across Antarctic sectors. Boxplots show the distribution of refined sector-based exposure values derived from the portion of each 100 km and 250 km colony buffer falling within each sector, shown separately for OISST and OSTIA. Points show individual sector-buffer pieces. The horizontal dashed line marks zero exposure.

### 2 Supplementary Tables

**Supplementary Table 1.** Adélie penguin colonies ranked 6 to 30 by mean composite exposure index across OISST and OSTIA within 100 km buffers. Mean exposure was calculated as the average of the OISST and OSTIA exposure indices for each colony. Dataset difference is calculated as OSTIA minus OISST.

| Rank | Species | Colony name | Longitude | Latitude | OISST exposure | OSTIA exposure | Mean exposure | Dataset difference |
| --- | --- | --- | --- | --- | --- | --- | --- | --- |
| 6 | Adélie | Cape Evensen (offshore rocks) | -65.7 | -66.2 | 1.56 | 1.43 | 1.5 | -0.13 |
| 7 | Adélie | Fish Islands | -65.4 | -66 | 1.56 | 1.43 | 1.5 | -0.13 |
| 8 | Adélie | Detaille Island | -66.8 | -66.9 | 1.64 | 1.33 | 1.48 | -0.31 |
| 9 | Adélie | Vieugue Island | -65.2 | -65.7 | 1.47 | 1.33 | 1.4 | -0.14 |
| 10 | Adélie | South of Martin Islands | -65.3 | -65.7 | 1.46 | 1.32 | 1.39 | -0.14 |
| 11 | Adélie | Islet next to Laktionov Island | -65.8 | -65.8 | 1.45 | 1.31 | 1.38 | -0.14 |
| 12 | Adélie | Armstrong Reef | -66.2 | -65.9 | 1.42 | 1.31 | 1.36 | -0.11 |
| 13 | Adélie | Darboux Island | -64.2 | -65.4 | 1.3 | 1.42 | 1.36 | 0.13 |
| 14 | Adélie | Berthelot Islands (excl. Green Island) | -64.1 | -65.3 | 1.28 | 1.43 | 1.36 | 0.14 |
| 15 | Adélie | Green Island | -64.1 | -65.3 | 1.27 | 1.42 | 1.35 | 0.15 |
| 16 | Adélie | Yalour Islands | -64.2 | -65.2 | 1.28 | 1.39 | 1.33 | 0.11 |
| 17 | Adélie | Barcroft Islands | -67.1 | -66.5 | 1.47 | 1.17 | 1.32 | -0.31 |
| 18 | Adélie | Winkle Island (two islets next to Winkle Island) | -65.7 | -65.5 | 1.41 | 1.22 | 1.32 | -0.2 |
| 19 | Adélie | Fizkin Island (islet northeast of Fizkin Island) | -65.5 | -65.5 | 1.4 | 1.24 | 1.32 | -0.16 |
| 20 | Adélie | Pleneau Island | -64.1 | -65.1 | 1.3 | 1.34 | 1.32 | 0.04 |
| 21 | Adélie | Petermann Island | -64.1 | -65.2 | 1.28 | 1.36 | 1.32 | 0.08 |
| 22 | Adélie | Northeast of Smiggers Island | -65.3 | -65.5 | 1.38 | 1.24 | 1.31 | -0.14 |
| 23 | Adélie | Smiggers Island | -65.4 | -65.5 | 1.38 | 1.24 | 1.31 | -0.14 |
| 24 | Adélie | Islet 1 km west of Lavosier Island | -66.8 | -66.1 | 1.4 | 1.2 | 1.3 | -0.2 |
| 25 | Adélie | Jingle Island | -65.3 | -65.4 | 1.37 | 1.23 | 1.3 | -0.14 |
| 26 | Adélie | Weller Island | -65.4 | -65.4 | 1.37 | 1.23 | 1.3 | -0.14 |
| 27 | Adélie | Port Charcot | -64 | -65.1 | 1.27 | 1.33 | 1.3 | 0.05 |
| 28 | Adélie | Kuno Point | -67.2 | -66.4 | 1.43 | 1.15 | 1.29 | -0.28 |
| 29 | Adélie | Trundle Island | -65.3 | -65.4 | 1.35 | 1.23 | 1.29 | -0.12 |
| 30 | Adélie | Christine Island | -64 | -64.8 | 1.33 | 1.2 | 1.27 | -0.14 |

**Supplementary Table 2.** Emperor penguin colonies ranked 6 to 30 by mean composite exposure index across OISST and OSTIA within 100 km buffers. Mean exposure was calculated as the average of the OISST and OSTIA exposure indices for each colony. Dataset difference is calculated as OSTIA minus OISST.

| Rank | Species | Colony name | Longitude | Latitude | OISST exposure | OSTIA exposure | Mean exposure | Dataset difference |
| --- | --- | --- | --- | --- | --- | --- | --- | --- |
| 6 | Emperor | Ledda Bay | -131 | -74.4 | -0.02 | 1.34 | 0.66 | 1.36 |
| 7 | Emperor | Bryan Coast | -85.3 | -73.2 | -0.23 | 1.32 | 0.55 | 1.54 |
| 8 | Emperor | Thurston Glacier, Mount Siple | -125.6 | -73.5 | 0.06 | 0.99 | 0.53 | 0.93 |
| 9 | Emperor | Cape Gates | -122.7 | -73.7 | 0.16 | 0.8 | 0.48 | 0.64 |
| 10 | Emperor | West Ice Shelf | 81.8 | -66.6 | 0.03 | 0.83 | 0.43 | 0.8 |
| 11 | Emperor | Snow Hill Island | -57.4 | -64.5 | -0.14 | 0.89 | 0.37 | 1.03 |
| 12 | Emperor | Posadowsky Bay | 89.4 | -66.8 | 0.36 | 0.22 | 0.29 | -0.14 |
| 13 | Emperor | Cruzen Island | -140.3 | -74.7 | -0.13 | 0.66 | 0.26 | 0.79 |
| 14 | Emperor | Bear Peninsula | -110.2 | -74.4 | -0.52 | 1.01 | 0.25 | 1.53 |
| 15 | Emperor | Peterson Bank | 110.2 | -65.9 | -0.01 | 0.35 | 0.17 | 0.36 |
| 16 | Emperor | Jason Peninsula | -60.7 | -66.1 | -0.07 | 0.17 | 0.05 | 0.24 |
| 17 | Emperor | Sabrina Coast | 121.1 | -66.2 | 0.12 | -0.1 | 0.01 | -0.22 |
| 18 | Emperor | Bowman Island | 103.1 | -65.2 | -0.04 | 0.02 | -0.01 | 0.06 |
| 19 | Emperor | Cape Washington | 165.4 | -74.6 | -0.33 | 0.29 | -0.02 | 0.62 |
| 20 | Emperor | Shackleton Ice Shelf | 96 | -65.1 | -0.28 | 0.17 | -0.05 | 0.45 |
| 21 | Emperor | Rupert Coast | -143.3 | -75.4 | -0.34 | 0.18 | -0.08 | 0.52 |
| 22 | Emperor | Karelin Bay | 85.4 | -66.4 | -0.04 | -0.21 | -0.12 | -0.17 |
| 23 | Emperor | Noville Peninsula | -98.4 | -71.8 | -0.36 | 0.02 | -0.17 | 0.38 |
| 24 | Emperor | Astrid | 8.3 | -69.9 | 0.23 | -0.58 | -0.18 | -0.81 |
| 25 | Emperor | Beaufort Island North | 166.9 | -76.9 | -0.28 | -0.07 | -0.18 | 0.21 |
| 26 | Emperor | Amanda Bay | 76.8 | -69.3 | 0.1 | -0.49 | -0.2 | -0.59 |
| 27 | Emperor | Atka | -8.1 | -70.6 | 0.08 | -0.57 | -0.25 | -0.65 |
| 28 | Emperor | Luitpold | -33.6 | -77.3 | 0.03 | -0.56 | -0.27 | -0.59 |
| 29 | Emperor | Franklin Island | 168.4 | -76.2 | -0.19 | -0.36 | -0.27 | -0.17 |
| 30 | Emperor | Cape Crozier | 169.3 | -77.5 | -0.37 | -0.23 | -0.3 | 0.14 |

**Supplementary Table 3.** Aggregate Southern Ocean marine heatwave events identified in OISST during 1982–2025, ordered by cumulative area-weighted burden. Events with cumulative burden ranks 1–10 are shown in italics and were classified as major events. Cumulative burden rank gives the within-dataset ranking based on cumulative area-weighted MHW burden, while event number is the sequential identifier assigned during event detection. Start, peak and end dates define the aggregate event window, and duration gives its length in days. Mean active-cell intensity is the event-average of the daily mean local MHW intensity across grid cells actively experiencing an MHW. Peak footprint is the maximum percentage of the Southern Ocean domain simultaneously affected, while mean footprint is the average affected percentage over the event duration.

| Cumulative burden rank | Event number | Start date | Peak date | End date | Duration (days) | Mean active-cell intensity (°C) | Peak footprint (%) | Mean footprint (%) |
| --- | --- | --- | --- | --- | --- | --- | --- | --- |
| *1* | *44* | *2025-01-02* | *2025-03-08* | *2025-08-21* | *232* | *1.15* | *20.18* | *14.57* |
| *2* | *43* | *2024-03-24* | *2024-06-25* | *2024-10-05* | *196* | *1.18* | *24.54* | *16.09* |
| *3* | *27* | *2016-12-21* | *2017-02-03* | *2017-05-03* | *134* | *1.26* | *26.66* | *19.22* |
| *4* | *39* | *2023-05-10* | *2023-07-20* | *2023-08-23* | *106* | *1.14* | *24.48* | *18.70* |
| *5* | *32* | *2019-12-31* | *2020-02-26* | *2020-03-31* | *92* | *1.35* | *20.24* | *15.82* |
| *6* | *2* | *1983-01-14* | *1983-02-04* | *1983-03-07* | *53* | *1.81* | *18.07* | *14.46* |
| *7* | *37* | *2022-05-29* | *2022-06-16* | *2022-08-10* | *74* | *1.17* | *15.52* | *10.73* |
| *8* | *38* | *2023-03-17* | *2023-04-23* | *2023-04-25* | *40* | *1.38* | *13.98* | *11.91* |
| *9* | *8* | *1992-06-15* | *1992-07-03* | *1992-07-19* | *35* | *1.00* | *16.41* | *13.75* |
| *10* | *16* | *1993-09-22* | *1993-09-28* | *1993-11-13* | *53* | *1.02* | *9.88* | *7.29* |
| 11 | 13 | 1993-01-04 | 1993-01-21 | 1993-02-06 | 34 | 1.44 | 9.16 | 7.28 |
| 12 | 34 | 2020-04-24 | 2020-04-29 | 2020-05-27 | 34 | 1.27 | 8.61 | 7.61 |
| 13 | 40 | 2023-08-27 | 2023-09-09 | 2023-09-12 | 17 | 1.24 | 15.41 | 13.94 |
| 14 | 31 | 2019-12-15 | 2019-12-24 | 2019-12-26 | 12 | 1.48 | 16.48 | 15.38 |
| 15 | 25 | 2013-01-18 | 2013-01-22 | 2013-01-29 | 12 | 1.51 | 15.65 | 13.81 |
| 16 | 9 | 1992-07-28 | 1992-08-03 | 1992-08-15 | 19 | 0.97 | 14.14 | 12.57 |
| 17 | 15 | 1993-08-13 | 1993-08-21 | 1993-09-04 | 23 | 0.93 | 13.40 | 9.64 |
| 18 | 46 | 2025-12-23 | 2025-12-26 | 2025-12-31 | 9 | 1.42 | 16.86 | 15.55 |
| 19 | 10 | 1992-09-02 | 1992-09-09 | 1992-09-19 | 18 | 0.93 | 13.73 | 11.42 |
| 20 | 29 | 2018-04-15 | 2018-04-24 | 2018-04-28 | 14 | 1.10 | 11.92 | 10.83 |
| 21 | 45 | 2025-09-11 | 2025-09-21 | 2025-09-25 | 15 | 1.02 | 11.33 | 10.04 |
| 22 | 14 | 1993-02-20 | 1993-02-24 | 1993-03-20 | 29 | 1.21 | 6.36 | 4.29 |
| 23 | 35 | 2020-07-07 | 2020-07-09 | 2020-07-26 | 20 | 1.20 | 6.66 | 5.78 |
| 24 | 1 | 1983-01-02 | 1983-01-05 | 1983-01-10 | 9 | 1.50 | 10.62 | 9.98 |
| 25 | 4 | 1985-01-04 | 1985-01-08 | 1985-01-09 | 6 | 1.70 | 13.82 | 13.10 |
| 26 | 3 | 1983-04-24 | 1983-05-02 | 1983-05-02 | 9 | 1.26 | 12.18 | 11.41 |
| 27 | 7 | 1992-05-17 | 1992-05-18 | 1992-05-24 | 8 | 1.23 | 14.66 | 12.83 |
| 28 | 17 | 1993-11-28 | 1993-12-06 | 1993-12-10 | 13 | 1.26 | 9.31 | 7.56 |
| 29 | 41 | 2023-09-25 | 2023-09-30 | 2023-10-04 | 10 | 1.21 | 10.82 | 10.23 |
| 30 | 12 | 1992-10-21 | 1992-10-28 | 1992-11-02 | 13 | 0.93 | 9.82 | 9.22 |
| 31 | 5 | 1985-02-23 | 1985-02-27 | 1985-03-04 | 10 | 1.20 | 9.71 | 8.86 |
| 32 | 23 | 2003-03-13 | 2003-03-18 | 2003-03-28 | 16 | 1.05 | 6.36 | 5.87 |
| 33 | 42 | 2023-10-14 | 2023-10-17 | 2023-10-19 | 6 | 1.22 | 12.78 | 12.50 |
| 34 | 33 | 2020-04-09 | 2020-04-16 | 2020-04-19 | 11 | 1.24 | 7.48 | 6.69 |
| 35 | 28 | 2017-05-26 | 2017-06-01 | 2017-06-03 | 9 | 1.10 | 8.31 | 7.39 |
| 36 | 19 | 1994-09-02 | 1994-09-04 | 1994-09-13 | 12 | 0.92 | 7.45 | 6.45 |
| 37 | 30 | 2019-03-17 | 2019-03-19 | 2019-03-22 | 6 | 1.04 | 9.35 | 8.97 |
| 38 | 36 | 2021-07-13 | 2021-07-17 | 2021-07-20 | 8 | 1.24 | 5.69 | 5.60 |
| 39 | 18 | 1994-08-11 | 1994-08-13 | 1994-08-18 | 8 | 0.95 | 7.48 | 6.66 |
| 40 | 26 | 2013-05-27 | 2013-06-02 | 2013-06-04 | 9 | 1.14 | 4.97 | 4.60 |
| 41 | 24 | 2006-03-27 | 2006-03-30 | 2006-03-31 | 5 | 1.30 | 7.06 | 6.76 |
| 42 | 20 | 1995-05-23 | 1995-06-01 | 1995-06-19 | 28 | 0.64 | 3.71 | 2.48 |
| 43 | 11 | 1992-09-27 | 1992-09-28 | 1992-10-01 | 5 | 0.96 | 8.53 | 8.35 |
| 44 | 6 | 1988-06-11 | 1988-06-13 | 1988-06-16 | 6 | 0.80 | 7.51 | 6.95 |
| 45 | 21 | 1995-07-10 | 1995-07-10 | 1995-07-22 | 13 | 0.48 | 6.49 | 5.28 |
| 46 | 22 | 2003-02-06 | 2003-02-08 | 2003-02-11 | 6 | 1.35 | 3.93 | 3.70 |

**Supplementary Table 4.** Aggregate Southern Ocean marine heatwave events identified in OSTIA during 1982–2025, ordered by cumulative area-weighted burden. Events with cumulative burden ranks 1–10 are shown in italics and were classified as major events. Column definitions follow Supplementary Table 3.

| Cumulative burden rank | Event number | Start date | Peak date | End date | Duration (days) | Mean active-cell intensity (°C) | Peak footprint (%) | Mean footprint (%) |
| --- | --- | --- | --- | --- | --- | --- | --- | --- |
| *1* | *4* | *1983-02-11* | *1983-02-28* | *1983-05-14* | *93* | *1.49* | *46.69* | *24.67* |
| *2* | *34* | *2024-05-09* | *2024-06-27* | *2024-10-25* | *170* | *0.83* | *28.32* | *23.08* |
| *3* | *20* | *2016-11-28* | *2017-01-28* | *2017-02-26* | *91* | *1.28* | *26.02* | *20.47* |
| *4* | *33* | *2023-06-06* | *2023-07-03* | *2023-10-23* | *140* | *0.77* | *27.57* | *21.31* |
| *5* | *36* | *2025-05-08* | *2025-06-22* | *2025-10-23* | *169* | *0.74* | *20.13* | *15.94* |
| *6* | *29* | *2019-11-27* | *2020-01-04* | *2020-02-11* | *77* | *1.17* | *22.08* | *17.84* |
| *7* | *8* | *1985-02-01* | *1985-02-06* | *1985-03-13* | *41* | *1.32* | *22.44* | *17.77* |
| *8* | *35* | *2025-01-01* | *2025-02-04* | *2025-02-06* | *37* | *1.29* | *21.34* | *18.77* |
| *9* | *37* | *2025-11-30* | *2025-12-27* | *2025-12-31* | *32* | *1.18* | *25.92* | *20.87* |
| *10* | *2* | *1982-10-25* | *1982-11-10* | *1982-11-23* | *30* | *1.26* | *28.76* | *19.87* |
| 11 | 21 | 2017-03-08 | 2017-03-09 | 2017-04-12 | 36 | 0.99 | 20.01 | 18.27 |
| 12 | 3 | 1983-01-10 | 1983-01-26 | 1983-02-03 | 25 | 1.47 | 23.47 | 16.40 |
| 13 | 25 | 2017-09-03 | 2017-10-02 | 2017-10-12 | 40 | 0.88 | 13.94 | 12.37 |
| 14 | 30 | 2020-05-06 | 2020-05-18 | 2020-06-14 | 40 | 0.89 | 14.11 | 11.67 |
| 15 | 9 | 1985-07-01 | 1985-07-09 | 1985-08-21 | 52 | 0.80 | 9.43 | 6.69 |
| 16 | 12 | 1989-10-28 | 1989-11-13 | 1989-11-16 | 20 | 1.14 | 13.25 | 11.61 |
| 17 | 18 | 2016-09-22 | 2016-10-10 | 2016-10-13 | 22 | 0.86 | 14.23 | 12.71 |
| 18 | 17 | 2013-01-08 | 2013-01-11 | 2013-01-17 | 10 | 1.43 | 16.98 | 16.46 |
| 19 | 19 | 2016-11-10 | 2016-11-15 | 2016-11-20 | 11 | 1.10 | 17.26 | 16.47 |
| 20 | 11 | 1989-08-28 | 1989-09-06 | 1989-09-16 | 20 | 0.97 | 11.13 | 8.47 |
| 21 | 16 | 2012-12-24 | 2012-12-25 | 2012-12-30 | 7 | 1.41 | 17.28 | 16.18 |
| 22 | 15 | 1991-01-10 | 1991-01-13 | 1991-01-18 | 9 | 1.32 | 13.27 | 12.18 |
| 23 | 28 | 2019-07-24 | 2019-07-27 | 2019-08-06 | 14 | 0.73 | 13.36 | 11.82 |
| 24 | 7 | 1984-03-30 | 1984-04-01 | 1984-04-10 | 12 | 1.03 | 10.96 | 9.66 |
| 25 | 5 | 1983-07-10 | 1983-07-11 | 1983-07-27 | 18 | 1.04 | 5.89 | 5.06 |
| 26 | 14 | 1990-12-03 | 1990-12-04 | 1990-12-11 | 9 | 1.02 | 10.09 | 9.84 |
| 27 | 10 | 1989-01-05 | 1989-01-07 | 1989-01-09 | 5 | 1.54 | 11.80 | 11.38 |
| 28 | 31 | 2020-07-31 | 2020-08-04 | 2020-08-09 | 10 | 0.76 | 9.61 | 9.01 |
| 29 | 23 | 2017-06-06 | 2017-06-09 | 2017-06-11 | 6 | 0.92 | 12.80 | 12.36 |
| 30 | 22 | 2017-05-13 | 2017-05-17 | 2017-05-17 | 5 | 0.84 | 15.81 | 15.28 |
| 31 | 27 | 2019-06-04 | 2019-06-07 | 2019-06-08 | 5 | 0.71 | 17.53 | 17.30 |
| 32 | 6 | 1983-09-11 | 1983-09-19 | 1983-09-24 | 14 | 0.81 | 8.11 | 5.30 |
| 33 | 32 | 2020-09-08 | 2020-09-10 | 2020-09-13 | 6 | 0.86 | 10.15 | 9.84 |
| 34 | 1 | 1982-09-01 | 1982-09-05 | 1982-09-10 | 10 | 0.88 | 5.81 | 5.54 |
| 35 | 24 | 2017-08-03 | 2017-08-05 | 2017-08-07 | 5 | 0.89 | 10.67 | 10.33 |
| 36 | 26 | 2018-08-21 | 2018-08-22 | 2018-08-25 | 5 | 0.96 | 9.06 | 8.84 |
| 37 | 13 | 1990-10-11 | 1990-10-18 | 1990-10-18 | 8 | 0.95 | 5.84 | 5.32 |
